# Spatial multi-omics reveals a spatial-temporal maturation model of cancer nests and stratifies clinical outcomes in triple-negative breast cancer

**DOI:** 10.64898/2026.12.15.774210

**Authors:** Zhen Wang, Baohua Jing, Qinglin Wang, Congying Lu, Qin Sun, Liang Cheng, Weidong Xin, Suohui Zhang, Song Han, Jingbao Zhang, Bin Kong

## Abstract

**Background:** Triple-negative breast cancer (TNBC) shows spatial and molecular heterogeneity. Conventional clinical staging fails to capture micro-architectural heterogeneity, and the mechanisms underlying the frequent divergence between pathological complete response (pCR) and disease-free survival (DFS) remain unclear. We built a spatial-temporal maturation model to explain this heterogeneity.

**Methods:** We combined bulk transcriptomics, single-cell RNA sequencing, spatial transcriptomics, and immunohistochemistry. We built a cancer nest maturation model to define distinct tumor functional states and derived a four-group classification from this model. *ILF2* marked structural maturity and *MIF* marked immune maturity. These two axes stratified patients into four groups. We used this four-group classification to validate our model, examined whether the classification was independent of TNM staging, and evaluated its predictive value for recurrence dynamics.

**Results:** We identified a spatial-temporal maturation trajectory for cancer nests, which was supported by the *ILF2/MIF* four-group classification and CAF-associated features. The central region of nascent cancer nests represents an *ILF2*-high proliferative core with an immune-desert phenotype. Mature peripheral regions become *ILF2*-low and acquire stromal *MIF* alongside immune exhaustion features. The *ILF2/MIF* classifier stratified patients according to pCR status and DFS, independently of T and N staging. Notably, the HH group had the most favorable overall prognosis, whereas the LH group exhibited the poorest prognosis and a delayed, late-recurrence pattern. This model also explains the “seed and soil” paradox: LL group had high metastatic potential but lacked the *MIF* shield, making them more vulnerable to immune clearance. Finally, the six TNBC subtypes may represent distinct functional niches along this maturation continuum.

**Conclusions:** We propose a cancer nest maturation model where *ILF2* and *MIF* define structural and immune maturation states. Collectively, our findings establish a spatial-temporal maturation framework that reinterprets pCR-DFS decoupling through an ecological lens, with the *ILF2/MIF* axis serving as a clinically tractable readout for this ecological program in TNBC.

## 1. Introduction

TNBC is an aggressive breast cancer subtype. It shows early metastasis and high recurrence risk, and its prognosis remains poor [1–3]. Neoadjuvant chemotherapy is standard for early-stage TNBC. pCR serves as a surrogate endpoint for DFS [4]. Clinical staging still relies on T, N, and M. These measures describe anatomical extent. They do not reflect micro-architectural heterogeneity within the primary tumor. This creates a clinical paradox. Some patients with pCR recur early, whereas some with residual disease achieve long remission [5]. pCR and DFS therefore diverge in a way that staging cannot explain. To address this gap, we developed a spatial-temporal maturation framework. The Lehmann classification divides TNBC into six subtypes: BL1, BL2, IM, MSL, LAR, and M [6]. It remains the most widely used transcriptomic system. This system, however, relies on bulk average signals. It treats tumors as homogeneous and captures only a single snapshot taken at biopsy [7]. However, it remains unclear whether these six subtypes represent stable phenotypes or different stages of nest maturation. Spatial transcriptomics has changed how we view the tumor microenvironment. Solid tumors are not uniform; they have organised spatial architecture [8,9]. Previous studies reported spatial differences in immune distribution and malignant phenotype [10]. However, whether these spatial features are functionally linked, and which molecular programs drive the ecological evolution of TNBC, remain open questions. Furthermore, we still lack a dynamic model to explain how cancer nests change in situ, especially the timing of late recurrence. We integrated public bulk, single-cell, and spatial transcriptomic data from TNBC. In single-cell data from primary human TNBC tissues, we identified tumor subpopulations in which proliferation and invasion were decoupled. This decoupling extended to cancer nest structural units, where the phenotype follows an ordered spatial gradient. We refer to the resulting framework as the spatial-temporal maturation model of cancer nests (hereafter cancer nest maturation): TNBC nests begin as proliferative cores and mature into immune-evasive peripheral regions. Spatial maturation is assessed along the center-to-periphery axis of the nest. Temporal maturation is inferred from the spatial gradient together with recurrence timing and treatment status.

We identified *ILF2* and *MIF* as markers of the structural and immune maturity axes, respectively. *ILF2* is enriched in the proliferative central core. Peripheral regions have lower *ILF2* and are infiltrated by exhausted CD8⁺ T cells. *MIF* shows a stage-dependent, dual-source distribution. In early nests, *MIF* originates predominantly from tumor cells, whereas in mature nests it is mainly derived from stromal cancer-associated fibroblasts (CAFs). This shift supports the formation of an immune shield at the periphery.

We built an *ILF2*/*MIF* four-group classification based on these two maturity axes. This spatial-temporal framework not only accounts for the pCR-DFS divergence but also places the traditional Lehmann subtypes along a unified maturation trajectory. Furthermore, this *ILF2*/*MIF* signature provides a measurable readout to characterize the ecological maturation state of TNBC cancer nests.

## 2. Methods

### 2.1 Data acquisition

Detailed experimental protocols, antibodies, gene sets, software versions, and parameter settings are provided in the Supplementary Methods.

#### 2.1.1 Bulk transcriptomic (microarray) data

Raw gene expression and matched clinical data were downloaded from GEO under accession number GSE25066 [11]. The dataset contained pre-normalized expression values (quantile-normalized, log₂-transformed) generated on the Affymetrix Human Genome U133A Array (GPL96). Samples were filtered to retain 189 patients with PAM50 basal-like breast cancer, which is commonly used as a molecular surrogate for TNBC [12]. All patients received standard neoadjuvant chemotherapy. pCR was defined as the absence of residual invasive carcinoma in the breast after neoadjuvant treatment. Matched clinical variables including age, nodal status, pCR, and DFS were extracted for these 189 patients.

#### 2.1.2 Single-cell RNA-seq data

Single-cell RNA-seq data were obtained from GEO under accession number GSE176078 [13]. The raw count matrix, gene list, cell barcodes, and metadata were imported into R. A Seurat object was constructed using the sparse count matrix [14]. Cells were subjected to quality control filtering, retaining cells with 200-7000 detected genes and a mitochondrial gene proportion below 20%. After normalization, variable feature identification, and scaling, PCA was conducted, and the top 20 principal components were used for nearest-neighbor finding, clustering, and UMAP dimensionality reduction. Epithelial cells were identified based on the positive expression of *EPCAM*, *KRT8*, *KRT18*, and *KRT19* [15]. Among the 26 breast cancer samples in GSE176078, 10 TNBC samples were retained according to clinical annotations, yielding 9,688 TNBC epithelial cells. An interferon (IFN) stress signature score was calculated for each cell using UCell. Cells with IFN stress scores above the 80th percentile were annotated as high-stress cells and excluded from downstream analysis. CopyKat was applied to infer aneuploid malignant cells, yielding 4,131 malignant cells.

#### 2.1.3 Spatial transcriptomics data

Spatial transcriptomics data were obtained from GEO under accession number GSE252176 (sample: GSM7996201), generated on the 10× Genomics Visium platform [16]. For external validation, four additional TNBC Visium samples (GSM6433595, GSM6433611, GSM6433625, and GSM6433607) were obtained from GSE210616 [17]. The filtered UMI count matrix, barcode list, feature list, tissue position file, and scale factor file were imported into R. A Seurat object was constructed using CreateSeuratObject (min.cells = 3), followed by normalization. Only spots with in_tissue = 1 were retained. Spatial coordinates were computed by multiplying pixel coordinates by the tissue scale factor. The same processing pipeline was applied to the four validation samples.

To avoid subjective manual annotation, spatial compartments were assigned in a data-driven manner. A tumor signature score was calculated for each spot as the mean expression of the combined HALLMARK_APICAL_JUNCTION and HALLMARK_G2M_CHECKPOINT gene sets. Spots with scores above the global median were designated as tumor-enriched, whereas the remainder were classified as non-tumor. Among tumor-enriched spots, the Euclidean distance to the nearest non-tumor spot was calculated using a k-nearest neighbor approach. tumor spots within the lowest 25th percentile of this distance were defined as peripheral, and the remainder as central. The same UCell gene sets used for single-cell analysis were applied to spatial data for signature scoring. Inter-compartment comparisons were performed using the Kruskal–Wallis test or Wilcoxon rank-sum test. Spearman’s rank correlation was used to evaluate associations between *ILF2/MIF* expression and spatial features. Pseudotime trajectory analysis of spatial spots was performed using Slingshot on the UMAP embedding, with the BL1 cluster as the starting point. Spatial gene expression visualization was performed using SpatialFeaturePlot.

### 2.2 Candidate gene screening

#### 2.2.1 Identification of genes associated with both pCR and DFS

We screened genes associated with both pCR and DFS in the GSE25066 cohort (n = 189). For each gene, expression values were dichotomized at the median into high and low groups. DFS-associated genes were identified using the log-rank test. Genes with P < 0.05 were considered significantly associated with DFS, yielding 666 genes. pCR-associated genes were identified using Fisher’s exact test. Genes with P < 0.01 were considered significantly associated with pCR, yielding 163 genes. The intersection yielded 47 candidate genes.

#### 2.2.2 Prioritization of candidate genes

To prioritize candidate genes, we focused on two criteria: pCR predictive significance and TNBC molecular subtype specificity. pCR significance was assessed using Fisher’s exact test P values. TNBC subtype specificity was assessed using one-way ANOVA across the six Lehmann subtypes. A composite rank score was defined as the sum of the individual ranks of pCR association significance and TNBC subtype specificity. *ILF2* ranked first among all 47 candidates (rank_pCR = 4, rank_ANOVA = 2; composite = 6). We opted for a transparent, hypothesis-driven composite ranking approach rather than machine learning-based feature selection to avoid overfitting in this exploratory screening phase and to maintain interpretability of the prioritization criteria.

#### 2.2.3 *MIF* screening in single-cell data

Malignant cells were stratified into *ILF2*-high and *ILF2*-low groups according to the global median of *ILF2* expression. Differential expression analysis was performed using the Wilcoxon rank-sum test (FindMarkers function). Genes with adjusted P < 0.05 and |log₂ fold change| > 0.25 were considered significantly differentially expressed. Spearman correlation analysis was then performed between *ILF2* and each significantly upregulated gene, and genes with positive correlation (rho > 0, P < 0.05) were retained. These genes were intersected with a custom-curated list of secreted immunomodulatory factors. This analysis yielded two candidate genes: *MIF* and *CXCL2. MIF* was selected based on its stronger positive correlation with *ILF2*, more significant differential expression, and its established role as a factor associated with immune suppression.

#### 2.2.4 *ILF2/MIF* four-group classification

Patients were stratified into four groups based on the global median expression of each gene: HH (*ILF2*-high/*MIF*-high), HL (*ILF2*-high/*MIF*-low), LH (*ILF2*-low/*MIF*-high), and LL (*ILF2*-low/*MIF*-low). The median cutoffs were determined based on the expression distribution within the GSE25066 bulk cohort.

### 2.3 Gene-signature scoring and correlation analysis

All single-sample gene signature scores were calculated using the UCell R package (v2.10.1). Gene sets were retrieved from MSigDB (Hallmark collection) and custom-curated sources. The six Lehmann TNBC subtype signatures were imported from the published lehmann_signatures.R resource and quantified via UCell. Lehmann subtypes were assigned using the TNBCtype balanced scoring algorithm for bulk transcriptomic data, whereas UCell scoring was used for single-cell and spatial transcriptomic data. Complete gene lists are provided in Supplementary Table 1.

Correlations between gene expression and signature scores were assessed using Spearman correlation tests across bulk, single-cell, and spatial datasets. Inter-group comparisons were performed using the Wilcoxon rank-sum test or Kruskal–Wallis test. P values were adjusted for multiple testing using the Benjamini-Hochberg method where applicable.

### 2.4 Construction of prognostic and predictive models

#### 2.4.1 DFS prognostic model

A prognostic model for DFS was constructed using univariate and multivariate Cox proportional hazards regression [18]. Candidate predictors included *ILF2* expression, age, T stage, N stage, AJCC stage, and pathologic response. Variables with P < 0.05 in univariate analysis were included in the multivariate analysis. The proportional hazards assumption was validated using Schoenfeld residuals. A nomogram integrating *ILF2* expression, nodal status, and pathologic response was constructed for 5-year DFS prediction. Model discrimination was quantified by the C-index and time-dependent receiver operating characteristic (ROC) curves, with discrimination performance summarized by the area under the curve (AUC). Calibration curves and decision curve analysis were performed. Patients were stratified into high- and low-risk groups, and Kaplan-Meier survival curves were compared using the log-rank test. Mediation analysis was performed using the Sobel test.

#### 2.4.2 pCR prediction model

A predictive model for neoadjuvant pCR was constructed with pathological response (pCR versus residual disease, RD) as the binary endpoint. Univariate logistic regression was performed to screen candidate predictors, including age, N stage, T stage, *MKI67*, and *ILF2* expression. Variables with P < 0.05 were entered into multivariate logistic regression. A nomogram was constructed using the rms package. Model performance was assessed using receiver operating characteristic (ROC) curves (quantified by AUC) with 200 bootstrap resamples, and decision curve analysis.

### 2.5 Patients and immunohistochemistry

#### 2.5.1 Tissue preparation and staining

Fifty-four archived FFPE TNBC core needle biopsy specimens, collected between 2020 and 2024, were retrospectively enrolled. IHC staining was performed to detect ILF2 and E-cadherin in all 54 cases, and paired E-cadherin-positive and -negative regions were identified in 28 cases for regional comparison. Clinical Ki-67 indices were retrieved from original diagnostic reports.

#### 2.5.2 Digital-slide scanning and quantification

All IHC-stained slides were digitally scanned using a whole-slide imaging system. Two compartment-specific integrated optical density (IOD) metrics were defined: nuclear/perinuclear IOD (NPN-IOD) and cytoplasmic IOD (CPN-IOD). For inter-patient comparison, five representative tumor regions were randomly selected from each section. For intra-specimen paired comparison, 28 cases contained spatially distinct E-cadherin-positive and -negative regions.

#### 2.5.3 Multiplex immunofluorescence (mIF) staining and image analysis

Multiplex immunofluorescence was performed on one representative FFPE TNBC specimen using a sequential TSA-based protocol to visualize Pan-CK, Vimentin, MIF, and DAPI. Detailed staining procedures, antibody stripping protocols, and image acquisition parameters are provided in Supplementary Methods 11.

### 2.6 Ethics statement

This retrospective study was approved by the Ethics Committee of the Affiliated Hospital of Qingdao University (approval number: QYFWZLL50208). All specimens were archived FFPE TNBC tissues, and the requirement for informed consent was waived due to the retrospective nature of the study. All patient data and specimens were fully anonymized. The study was performed in accordance with the Declaration of Helsinki. Public datasets were obtained from public repositories (GSE25066, GSE176078, GSE252176, and GSE210616); no additional ethical approval was required for their re-analysis.

### 2.7 Statistical analysis

All statistical analyses were performed in R (v4.4.1). Inter-group comparisons were conducted using the Wilcoxon rank-sum test or Kruskal–Wallis test. Correlations were assessed using Spearman correlation. Fisher’s exact test was used for categorical comparisons of pCR rates. Survival analyses were performed using Cox proportional hazards regression and the Kaplan-Meier method with the log-rank test. Model discrimination was assessed using the C-index and time-dependent ROC [19]. Nomograms and calibration curves were constructed using rms [20]. Decision curve analysis was performed using dcurves [21]. Mediation analysis was performed using the Sobel test [22]. The Benjamini-Hochberg FDR correction was applied to the differential expression analysis and multiple inter-group comparisons. A two-tailed P value < 0.05 was considered statistically significant.

## 3. Results

### 3.1 *ILF2* is identified as a candidate marker associated with both pCR and DFS in TNBC

To identify genes that could simultaneously inform neoadjuvant therapeutic response and long-term clinical outcomes, we screened the GSE25066 TNBC cohort (n = 189) using pCR and DFS as two independent endpoints. This analysis identified 666 genes significantly associated with DFS (P < 0.05) and 163 genes associated with pCR (P < 0.01), with 47 genes shared between the two sets (Fig. 1A). The complete lists of these 666 and 163 genes, along with the prioritized ranking of the 47 overlapping candidates, are provided in Supplementary Tables 2-4. To prioritize candidate genes, we focused on pCR predictive significance and TNBC molecular subtype specificity. A composite rank score was calculated by summing the ranks of pCR significance and subtype specificity (ANOVA across six Lehmann subtypes). *ILF2* emerged as the top-ranked candidate among all 47 candidates (rank_pCR = 4, rank_**ANOVA** = 2; composite = 6; Fig. 1B). No other gene achieved a composite rank below 10. *ILF2* was therefore selected as the key candidate gene for downstream multi-omics validation.

**Figure 1.**
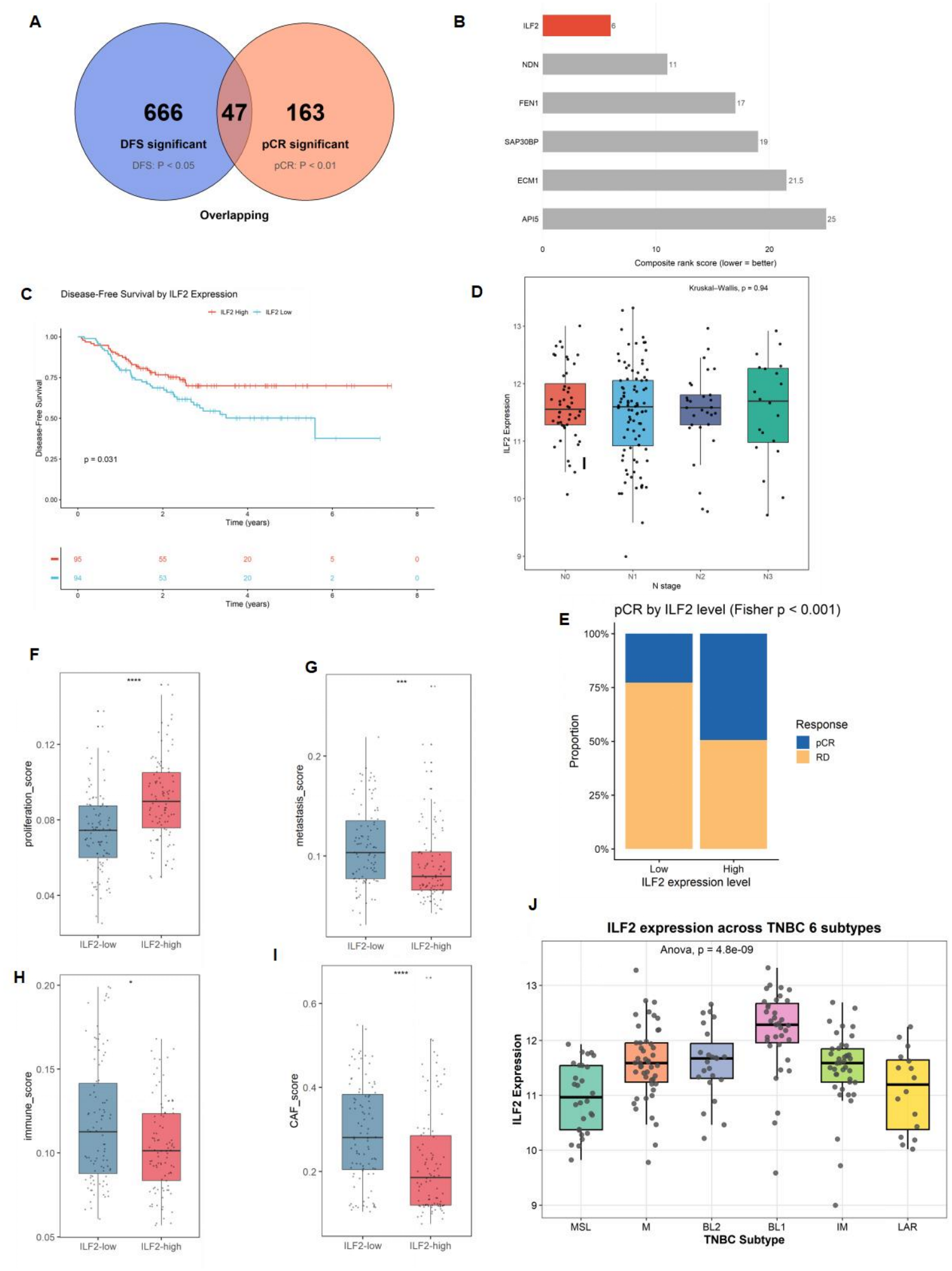
Identification of ILF2 as a candidate gene associated with both pCR and DFS in TNBC. **(A)** Venn diagram illustrating the overlap of genes significantly associated with DFS (P < 0.05, n = 666) and pCR (P < 0.01, n = 163). A total of 47 genes were shared between the two sets. **(B)** Bar plot displaying the composite rank score, defined as the sum of the ranks for pCR significance and TNBC subtype specificity, for the top candidate genes. ILF2 ranked first among all 47 candidates (rank_pCR = 4, rank_ANOVA = 2; composite = 6). No other gene achieved a composite rank below 10. **(C)** Kaplan-Meier curve of disease-free survival (DFS) stratified by ILF2 expression (high vs. low). P value was calculated using the log-rank test (P = 0.031). **(D)** Box plot of ILF2 expression across nodal stages (N0-N3). P value was calculated using the Kruskal–Wallis test (P = 0.94). **(E)** Stacked bar plot showing the proportion of patients achieving pathological complete response (pCR) versus residual disease (RD) in ILF2-high and ILF2-low groups. P value was calculated using Fisher’s exact test (P < 0.001). **(F-I)** Box plots of proliferation score (F), metastasis score (G), immune score (H), and CAF score (I) in ILF2-high versus ILF2-low tumors. P values were calculated using the Wilcoxon rank-sum test. **(J)** Box plot of ILF2 expression across the six TNBC Lehmann subtypes (BL1, BL2, IM, M, MSL, LAR). P value was calculated using one-way ANOVA (P = 4.8 × 10⁻⁹). Statistical analysis: Group comparisons were performed using the Kruskal – Wallis test, Wilcoxon rank-sum test, Fisher’s exact test, log-rank test, or one-way ANOVA, as indicated in each panel. *P < 0.05, **P < 0.01, ***P < 0.001; ns, not significant.

Clinically, patients with high *ILF2* expression showed longer DFS (log-rank P = 0.031; Fig. 1C) and a higher pCR rate than those with low *ILF2* (Fisher’s exact test, P < 0.001; Fig. 1E). *ILF2* expression was not associated with nodal stage (Kruskal–Wallis, P = 0.94; Fig. 1D), indicating that its clinical association was not merely a reflection of tumor burden. *ILF2* expression also differed significantly across the six TNBC Lehmann subtypes (ANOVA, P = 4.8 × 10⁻⁹; Fig. 1J).

Functionally, tumors with high and low *ILF2* expression exhibited distinct profiles in proliferation, metastasis, immune infiltration, and stromal (CAF) content (Fig. 1F-I). High *ILF2* expression was associated with increased proliferation but decreased metastasis, immune infiltration, and CAF scores—a pattern consistent with an early-stage, matrix-poor proliferative cancer nest phenotype. These clinical and functional features suggest that *ILF2* may be a candidate marker affecting both treatment response and long-term prognosis.

### 3.2 *ILF2*-based models predict pCR and DFS

We next evaluated whether *ILF2* could improve pCR and DFS prediction. In univariate Cox analysis, high *ILF2* expression was associated with improved DFS (HR = 0.527, 95% CI 0.315–0.884, P = 0.015), whereas N2 stage (HR = 2.850, 95% CI 1.270–6.396, P = 0.011) and residual disease after neoadjuvant therapy (HR = 5.588, 95% CI 2.543–12.277, P < 0.001) were associated with poorer DFS (Fig. 2A). In multivariate Cox analysis, nodal status and residual disease remained independently associated with DFS, whereas *ILF2* did not retain independent prognostic significance (HR = 0.760, 95% CI 0.447-1.291, P = 0.310) (Fig. 2B).

**Figure 2.**
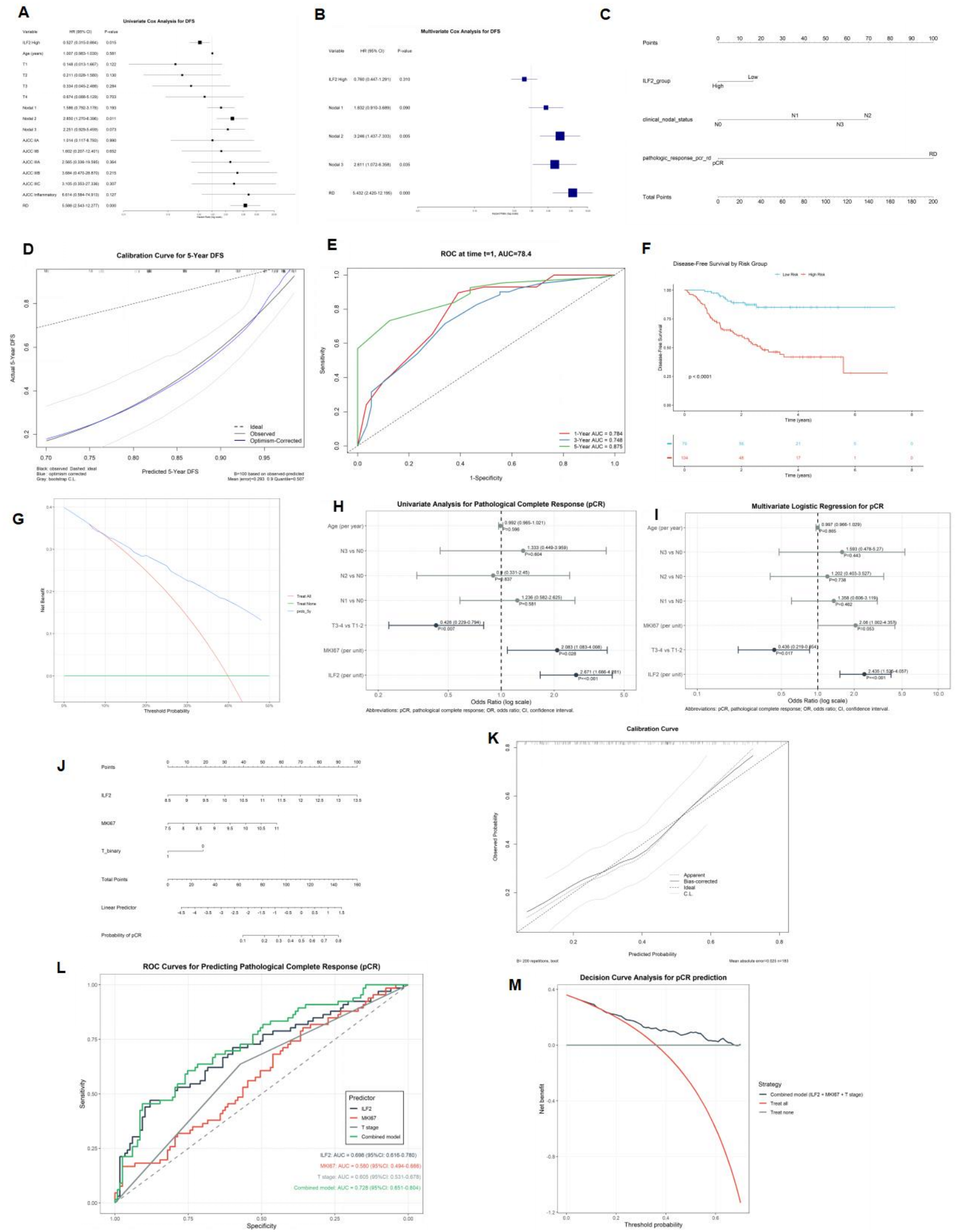
*ILF2*-based models predict pCR and DFS. **(A)** Forest plot of univariate Cox regression analysis for DFS. Hazard ratios (HRs) with 95% confidence intervals (CIs) are shown for *ILF2* expression, age, T stage, nodal status, AJCC stage, and pathologic response. *ILF2*-high was associated with improved DFS (HR = 0.527, 95% CI 0.315-0.884, P = 0.015). **(B)** Forest plot of multivariate Cox regression analysis for DFS. After adjustment, nodal status and residual disease remained independently associated with DFS, whereas *ILF2* did not retain independent prognostic significance (HR = 0.760, 95% CI 0.447-1.291, P = 0.310). **(C)** Nomogram incorporating *ILF2* expression, nodal status, and pathologic response for predicting 5-year DFS probability. **(D)** Calibration curve for the 5-year DFS nomogram. The x-axis represents predicted 5-year DFS probability, and the y-axis represents actual 5-year DFS probability. The diagonal dashed line indicates ideal calibration. **(E)** Time-dependent ROC curves for DFS prediction at 1, 3, and 5 years. The area under the curve (AUC) values were 0.784, 0.748, and 0.875, respectively. **(F)** Kaplan-Meier curve of DFS stratified by risk group (high risk vs. low risk) derived from the multivariate Cox model. P value was calculated using the log-rank test (P < 0.001). **(G)** Decision curve analysis (DCA) for the 5-year DFS prediction model. The y-axis represents net benefit. The model (blue line) is compared with treat-all (red line) and treat-none (green line) strategies. **(H)** Forest plot of univariate logistic regression analysis for pCR. Odds ratios (ORs) with 95% CIs are shown for *ILF2*, *MKI67*, T stage, nodal stage, and age. *ILF2* (OR = 2.671, 95% CI 1.666-4.281, P < 0.001) and *MKI67* (OR = 2.083, 95% CI 1.083-4.008, P = 0.028) were significantly associated with pCR. **(I)** Forest plot of multivariate logistic regression analysis for pCR. *ILF2* remained independently associated with pCR (P < 0.001), together with T stage (P = 0.017), whereas *MKI67* did not retain statistical significance (P = 0.053). **(J)** Nomogram incorporating *ILF2*, *MKI67*, and T stage for predicting pCR probability. **(K)** Calibration curve for the pCR nomogram. The diagonal dashed line indicates ideal calibration. **(L)** ROC curves for predicting pCR. The combined model *(ILF2 + MKI67* + T stage) achieved an AUC of 0.728 (95% CI 0.651-0.804). DeLong tests showed that the combined model significantly outperformed *MKI67* alone (P = 0.001) and T stage alone (P < 0.001), but not *ILF2* alone (P = 0.255). **(M)** Decision curve analysis (DCA) for the pCR prediction model. The combined model (blue line) is compared with treat-all (red line) and treat-none (green line) strategies.

For pCR, univariate logistic regression identified *ILF2* (OR = 2.671, 95% CI 1.666-4.281, P < 0.001) and *MKI67* (OR = 2.083, 95% CI 1.083-4.008, P = 0.028) as associated factors (Fig. 2H). In multivariate logistic regression, *ILF2* remained independently associated with pCR (P < 0.001), together with T stage (P = 0.017), while *MKI67* did not retain statistical significance (P = 0.053) (Fig. 2I).

To test whether the prognostic effect of *ILF2* on DFS is mediated through pCR, we performed an exploratory mediation analysis using the Sobel test. The indirect effect of *ILF2* on DFS through pCR was significant (Sobel Z = −2.767, P = 0.006), whereas the direct effect was close to zero (c′ = 0.011). These estimates should be interpreted as approximate given the non-linearity of the Cox model, as previously described [23,24]. To translate these findings into clinically applicable tools, we constructed a nomogram integrating *ILF2*, nodal status, and pathologic response for 5-year DFS prediction (Fig. 2C). The model showed good calibration (Fig. 2D) and acceptable discrimination, with 1-, 3-, and 5-year AUCs of 0.784, 0.748, and 0.875, respectively (Fig. 2E), and a C-index of 0.715 (SE = 0.031). Risk stratification significantly separated patients with different DFS (P < 0.001; Fig. 2F). Decision curve analysis confirmed a higher net benefit than treat-all or treat-none strategies (Fig. 2G).

Similarly, for pCR prediction, a nomogram integrating *ILF2*, *MKI67*, and T stage (Fig. 2J) showed good calibration (Fig. 2K) and discrimination (combined model AUC = 0.728; Fig. 2L). DeLong tests showed that the combined model significantly outperformed *MKI67* alone (P = 0.001) and T stage alone (P < 0.001), but not *ILF2* alone (P = 0.255). Decision curve analysis confirmed a superior net benefit (Fig. 2M).

Together, these models suggest that *ILF2* expression is closely associated with cancer nest maturation status, and its prognostic association parallels pathologic response, positioning *ILF2* as a concomitant spatial biomarker rather than an established mechanistic driver. To understand the biological basis of this observation, we next dissected the intrinsic features of *ILF2*-high tumors using bulk and single-cell transcriptomics.

### 3.3 Bulk and single-cell transcriptomic profiling reveals a dichotomous *ILF2*-associated phenotype

*ILF2*-high tumors exhibited a significantly lower ImmuneScore (Wilcoxon rank-sum test, P = 0.029), a lower StromalScore (P = 1.6 × 10⁻⁵), and higher tumor purity (P = 0.0021) compared with *ILF2*-low tumors (Fig. 3A). Correlation analyses identified positive associations of *ILF2* with proliferation-related signatures and *CDH1*, while *ILF2* was negatively associated with *VIM*, metastasis score, immune score, CAF score, and additional stromal and immune features (Fig. 3B). At the individual feature level, *ILF2* was positively correlated with *MKI67* (R = 0.15, P = 0.036; Fig. 3D), proliferation score (R = 0.46, P = 2.05 × 10⁻¹¹; Fig. 3E), and *CDH1* (R = 0.36, P = 3.03 × 10⁻⁷; Fig. 3F). In contrast, *ILF2* was negatively correlated with *VIM* (R = −0.16, P = 0.032; Fig. 3G), metastasis score (R = −0.31, P = 1.78 × 10⁻⁵; Fig. 3H), M2 macrophage score (R = −0.20, P = 0.006; Fig. 3I), and CD8⁺ T cell score (R = −0.22, P = 0.003; Fig. 3J). Similarly, *ILF2* was negatively correlated with immune score (R = −0.20, P = 0.005; Fig. 3K), CAF score (R = −0.39, P = 2.09 × 10⁻⁸; Fig. 3L), and TGF-β score (R = −0.20, P = 0.007; Fig. 3M).

**Figure 3.**
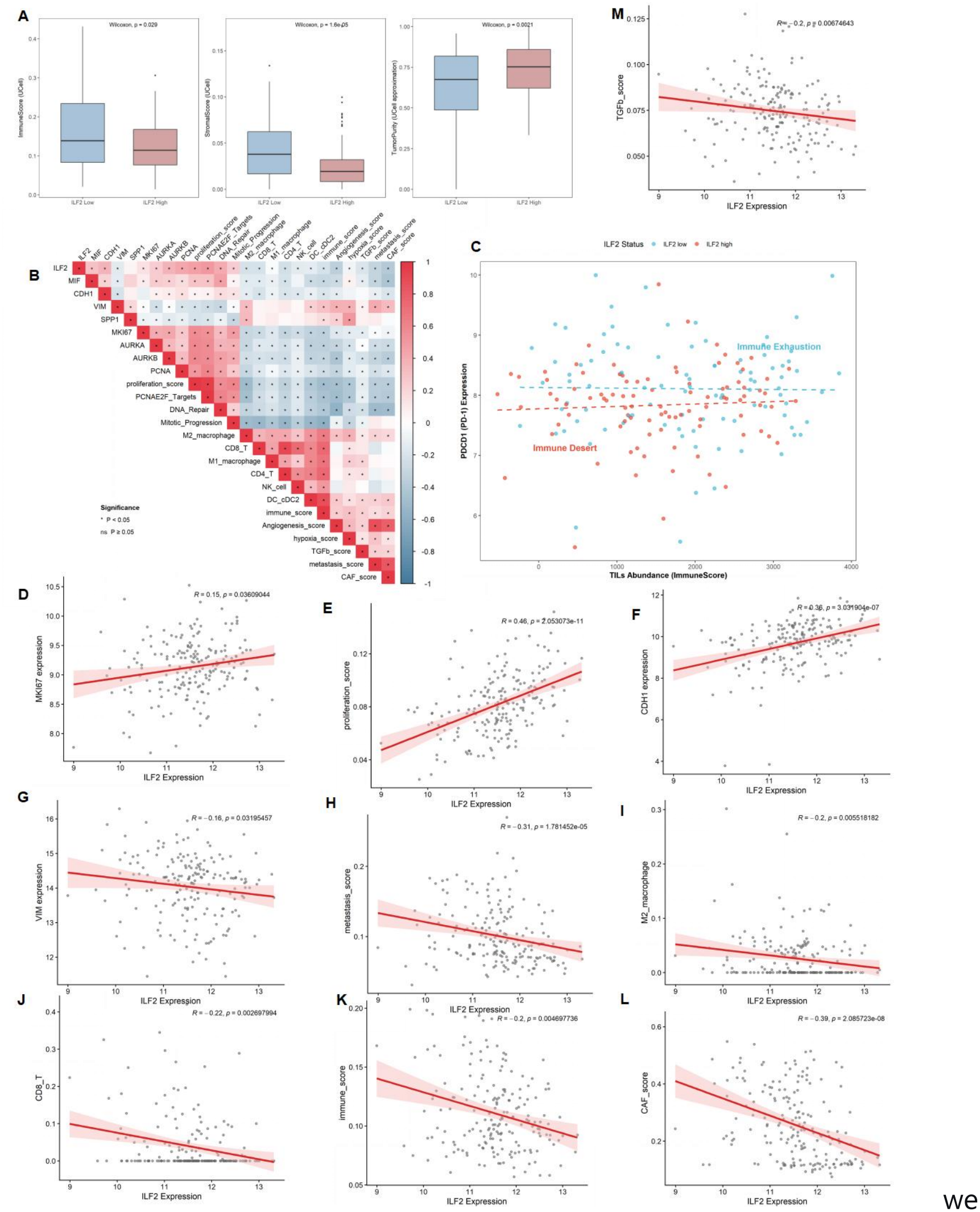
Bulk transcriptomic profiling reveals a dichotomous *ILF2*-associated phenotype in TNBC. **(A)** Box plots comparing ImmuneScore, StromalScore, and tumor purity between *ILF2*-high and *ILF2*-low tumors. *ILF2*-high tumors exhibited significantly lower ImmuneScore (P = 0.029), lower StromalScore (P = 1.6 × 10⁻⁵), and higher tumor purity (P = 0.0021). P values were calculated using the Wilcoxon rank-sum test. **(B)** Correlation heatmap of *ILF2* expression with malignant, immune, and stromal gene signatures. Color intensity represents the Spearman correlation coefficient (red, positive; blue, negative). Asterisks indicate statistical significance (*P < 0.05). **(C)** Scatter plot of TIL abundance against *PDCD1* expression, with points colored by *ILF2* expression group (*ILF2*-high, red; *ILF2*-low, blue). *ILF2*-high tumors were concentrated in the low-TIL/low-*PDCD1* region (immune desert), whereas *ILF2*-low tumors tended to localize to the high-TIL/high-*PDCD1* region (immune exhaustion). **(D-M)** Scatter plots showing correlations between *ILF2* expression and *MKI67* (D), proliferation score (E), *CDH*1 (F), *VIM* (G), metastasis score (H), M2 macrophage score (I), CD8⁺ T cell score (J), immune score (K), CAF score (L), and TGF-β score (M). Spearman correlation coefficients (R) and P values are shown in each panel. Red lines indicate linear regression fits with 95% confidence intervals.

On the two-dimensional TIL-*PDCD1* plot, *ILF2*-high tumors were concentrated within the low-TIL/low-*PDCD1* region, whereas *ILF2*-low tumors tended to localize to the high-TIL/high-*PDCD1* region (Fig. 3C). Additional correlation panels supported these associations (Fig. S1, S2).

To dissect the cellular programs associated with *ILF2*, we performed single-cell RNA sequencing analysis of malignant cells. A total of 13 malignant cell clusters were identified, and *ILF2* exhibited inter-cluster expression heterogeneity (Fig. S4A-B). Within malignant cells, *ILF2*-high cells exhibited significantly higher *MKI67* expression (Fig. 4A-B) and proliferation scores (Fig. 4C-D) compared with *ILF2*-low cells. *ILF2*-high subclones showed higher *AURKB, PCNA, PCNA-E2F* targets, DNA repair, TGF-β, and hypoxia signatures, alongside lower angiogenesis scores (Fig. S3B-E, H-J; Fig. S4C-L). *AURKA*, mitotic progression, and *CDH1* did not show significant differences (Fig. S3A, F, G). In contrast, *ILF2*-high cells showed lower *VIM* expression (Fig. 4E-F) and a lower metastasis-associated signature score (Fig. 4G-H), while *SPP1* expression was also lower (Fig. 4I-J). *ILF2*-high malignant cells exhibited lower immune signature scores (Fig. 4K-L). Pseudotime trajectory analysis, using the highest-proliferation cluster as the starting point (Fig. S4M), suggested that *ILF2* expression decreased along the inferred maturation trajectory. Proliferation scores exhibited a progressive wave-like increase, EMT and immune scores increased progressively, TGF-β scores initially decreased and then increased, and hypoxia scores initially increased before gradually declining (Fig. 4M). LAR score was significantly higher in *ILF2*-high cells, whereas BL1, BL2, M, IM, and MSL were enriched in *ILF2*-low cells (Fig. 4N and Fig. S3K-O). Along pseudotime, LAR appeared to be enriched at the early stage, BL1 and BL2 at the intermediate stage, and M at the late stage (Fig. 4O and Fig. S4O).

**Figure 4.**
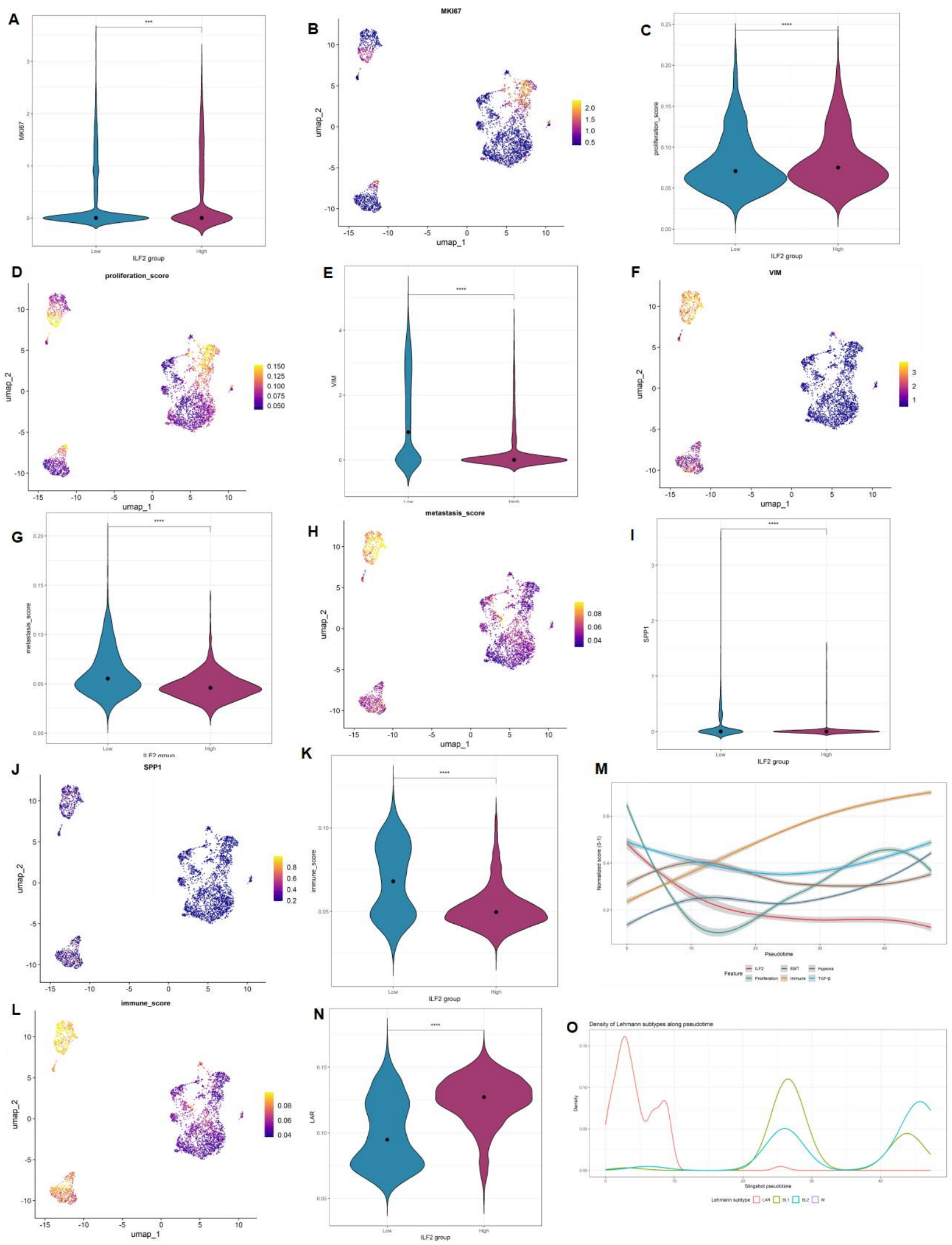
Single-cell transcriptomic profiling characterizes tumor-intrinsic *ILF2*-associated malignant programs in TNBC. **(A)** Violin plot of *MKI67* expression in *ILF2*-high versus *ILF2*-low malignant cells. P value was calculated using the Wilcoxon rank-sum test (P < 0.001). **(B)** UMAP projection of malignant cells colored by *MKI67* expression. **(C)** Violin plot of proliferation score in *ILF2*-high versus *ILF2*-low malignant cells (P < 0.001). **(D)** UMAP projection of malignant cells colored by proliferation score. **(E)** Violin plot of *VIM* expression in *ILF2*-high versus *ILF2*-low malignant cells (P < 0.001). **(F)** UMAP projection of malignant cells colored by *VIM* expression. **(G)** Violin plot of metastasis-associated signature score in *ILF2*-high versus *ILF2*-low malignant cells (P < 0.001). **(H)** UMAP projection of malignant cells colored by metastasis-associated signature score. **(I)** Violin plot of *SPP1* expression in *ILF2*-high versus *ILF2*-low malignant cells (P < 0.001). **(J)** UMAP projection of malignant cells colored by *SPP1* expression. **(K)** Violin plot of immune signature score in *ILF2*-high versus *ILF2*-low malignant cells (P < 0.001). **(L)** UMAP projection of malignant cells colored by immune signature score. **(M)** Pseudotime trajectory analysis of malignant cells, showing dynamic changes in proliferation, EMT, immune, TGF-β, and hypoxia signature scores along the inferred maturation trajectory. The highest-proliferation cluster served as the starting point. **(N)** Violin plot of LAR signature score in *ILF2*-high versus *ILF2*-low malignant cells. LAR score was significantly higher in *ILF2*-high cells (P < 0.001). **(O)** Distribution of Lehmann subtypes along pseudotime. LAR was enriched at early pseudotime, whereas BL1 and BL2 were distributed at intermediate pseudotime, and M at late pseudotime. Statistical significance was determined using the Wilcoxon rank-sum test. *P < 0.05, **P < 0.01, ***P < 0.001, ****P < 0.0001; ns, not significant.

These data suggest that *ILF2*-high tumors are characterized by high proliferation and immune-desert features. We next sought to validate the spatial distribution of *ILF2* in TNBC tissues by immunohistochemistry.

### 3.4 Immunohistochemical validation of ILF2 spatial distribution in TNBC tissues

We performed immunohistochemical staining of E-cadherin and ILF2 in primary TNBC specimens. Representative E-cadherin immunostaining is shown in Fig. 5A. A panoramic view of the whole tumor section is presented in Fig. 5D, with magnified views showing the central region of cancer nests (Fig. 5E) and the peripheral stromal compartment (Fig. 5F). Spatially, ILF2 exhibited both cytoplasmic and nuclear localization in tumor cells, with predominant cytoplasmic staining. Cancer nest centers were characterized by large nuclei with high nuclear-to-cytoplasmic ratios and high ILF2 expression, accompanied by sparse CAFs. In contrast, cancer nest peripheries showed condensed nuclei, reduced ILF2 expression, and abundant CAFs (Fig. 5A, 5D-F).

**Figure 5.**
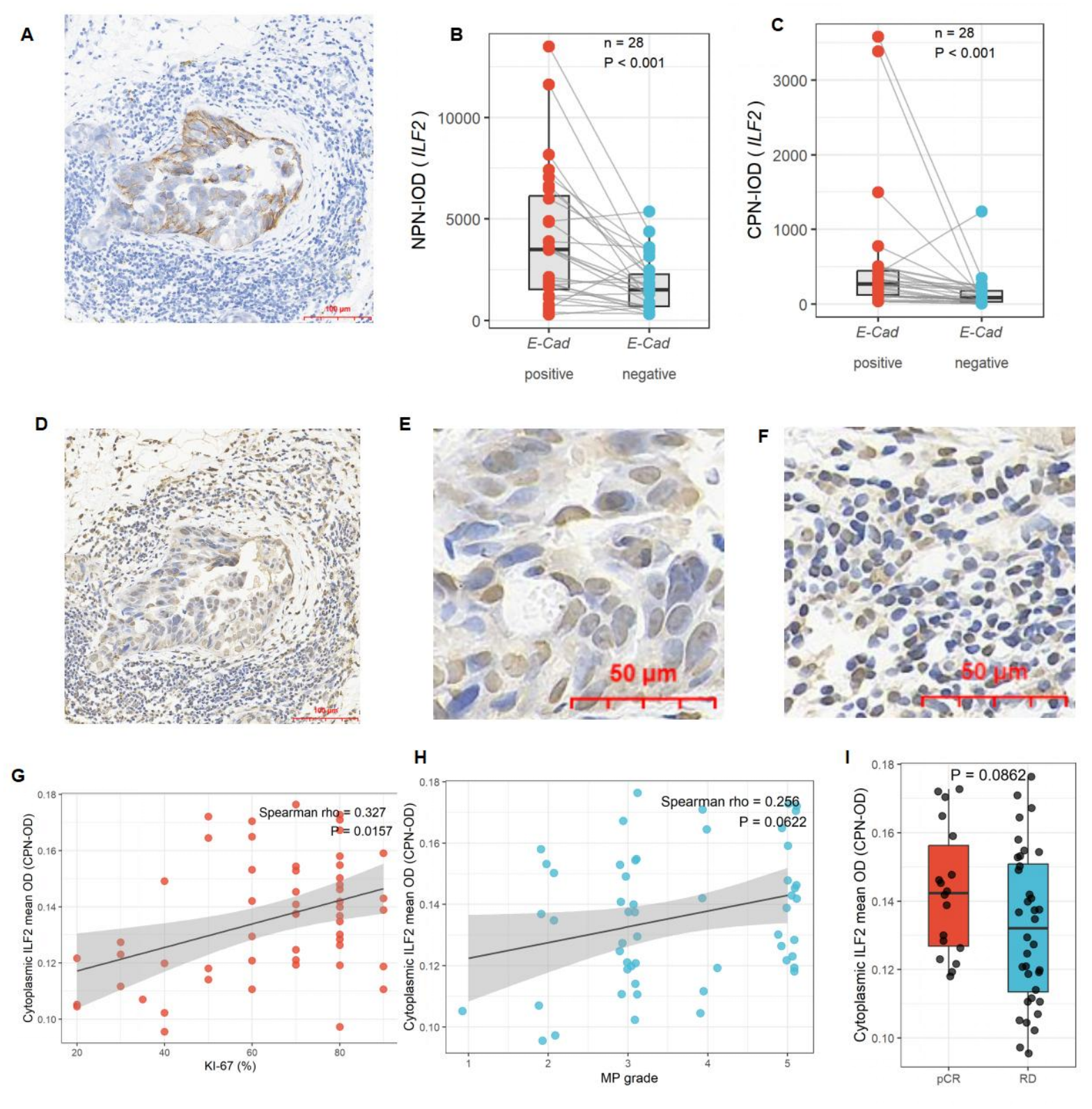
Immunohistochemical validation of ILF2 spatial distribution in TNBC tissues. **(A)** Representative immunohistochemical staining of E-cadherin in a primary TNBC specimen. Scale bar, 100 μm. **(B)** Box plot comparing nuclear/perinuclear ILF2 IOD (NPN-IOD) between E-cadherin-positive and E-cadherin-negative regions within the same tumor section (n = 28 paired regions). P value was calculated using the Wilcoxon signed-rank test (P < 0.001). **(C)** Box plot comparing cytoplasmic ILF2 IOD (CPN-IOD) between E-cadherin-positive and E-cadherin-negative regions (n = 28 paired regions). P value was calculated using the Wilcoxon signed-rank test (P < 0.001). **(D)** Panoramic view of the whole tumor section showing the central and peripheral regions of a cancer nest. Scale bar, 100 μm. **(E)** Magnified view of the central region of a cancer nest, showing large nuclei with high nuclear-to-cytoplasmic ratios and high ILF2 expression, accompanied by sparse CAFs. Scale bar, 50 μm. **(F)** Magnified view of the peripheral region of a cancer nest, showing condensed nuclei, reduced ILF2 expression, and abundant CAFs. Scale bar, 50 μm. **(G)** Scatter plot showing the correlation between cytoplasmic ILF2 CPN-IOD and Ki-67 index (n = 54). Spearman rho = 0.327, P = 0.0157. The line indicates linear regression with 95% confidence interval. **(H)** Scatter plot showing the correlation between cytoplasmic ILF2 CPN-IOD and MP histological grade (n = 54). Spearman rho = 0.266, P = 0.0622. The line indicates linear regression with 95% confidence interval. **(I)** Box plot comparing cytoplasmic ILF2 CPN-IOD between patients achieving pathological complete response (pCR) and those with residual disease (RD) (n = 54). P value was calculated using the Wilcoxon rank-sum test (P = 0.0862).

Quantitative IHC analysis showed that the NPN-IOD of ILF2 was significantly higher in E-Cad-positive tumor regions than in E-Cad-negative regions (n = 28, P < 0.001; Fig. 5B). Consistently, CPN-IOD was higher in E-Cad-positive areas (P < 0.001; Fig. 5C). The detailed region-specific quantitative parameters for all 28 paired cases are provided in Supplementary Table 5. Cytoplasmic ILF2 CPN-IOD showed a moderate positive correlation with the Ki-67 index (Spearman rho = 0.327, P = 0.0157; Fig. 5G), a weak positive trend with Miller-Payne (MP) histological grade (Spearman rho = 0.266, P = 0.0622; Fig. 5H), and a marginal trend toward higher values in patients achieving pCR relative to RD (P = 0.0862; Fig. 5I). The detailed quantitative IHC parameters for all 54 patients are provided in Supplementary Table 6. Together, these findings suggest that ILF2 exhibits a compartmentalized pattern within cancer nests, with enrichment in the central region and reduction in the peripheral stroma.

### 3.5 Spatial transcriptomic profiling reveals compartmentalized *ILF2* expression associated with cancer nest maturation

To resolve the spatial organization of *ILF2*-associated programs, we performed spatial transcriptomic profiling of TNBC tissues. Cancer nests were partitioned into central, peripheral, and non-tumor niches. *ILF2* expression was significantly higher in central regions compared with peripheral and non-tumor regions (Kruskal–Wallis P < 2 × 10⁻¹⁶; Fig. S5A, Fig. S6A). The proliferation score and proliferation-related features (*MKI67, AURKA, AURKB, PCNA, PCNA-E2F* targets, and DNA repair) were also enriched in central regions (Fig. 6A-B, Fig. S5B-G, Fig. S6B-G), and mitotic progression differed significantly across niches (P = 7 × 10⁻⁶; Fig. S5H, Fig. S6H). The metastasis-associated signature score was significantly higher in peripheral regions (P < 2 × 10⁻¹⁶; Fig. 6C-D). *VIM* was expressed at low levels in central regions and at high levels in peripheral and non-tumor regions (P = 1.8 × 10⁻¹⁴; Fig. S5I, Fig. S6I); *CDH1* showed the opposite pattern (P < 2 × 10⁻¹⁶; Fig. S5J, Fig. S6J).

**Figure 6.**
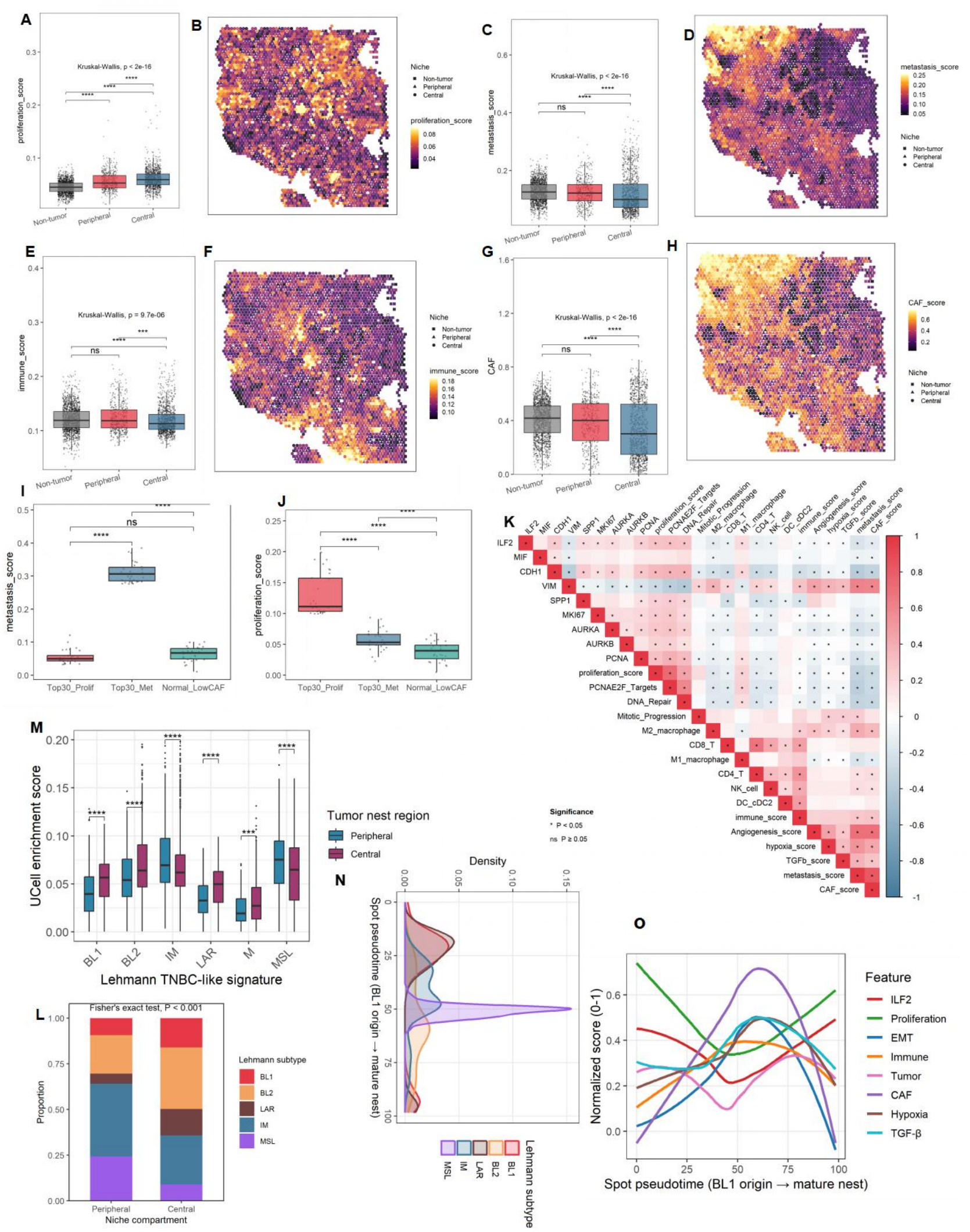
Spatial transcriptomic profiling reveals compartmentalized *ILF2* expression associated with cancer nest maturation in TNBC. **(A)** Box plot comparing proliferation score across non-tumor, peripheral, and central niches. P value was calculated using the Kruskal–Wallis test (P < 2 × 10⁻¹⁶). **(B)** Spatial spot plot showing proliferation score across the tissue section. Spots are color-coded by niche (non-tumor, peripheral, central) and overlaid with a color scale representing the proliferation score. **(C)** Box plot comparing metastasis score across non-tumor, peripheral, and central niches. Kruskal–Wallis test, P < 2 × 10⁻¹⁶. **(D)** Spatial spot plot showing metastasis score. **(E)** Box plot comparing immune score across non-tumor, peripheral, and central niches. Kruskal–Wallis test, P = 9.7 × 10⁻⁶. **(F)** Spatial spot plot showing immune score. **(G)** Box plot comparing CAF score across non-tumor, peripheral, and central niches. Kruskal–Wallis test, P < 2 × 10⁻¹⁶. **(H)** Spatial spot plot showing CAF score. **(I)** Box plot comparing proliferation score among Top30 proliferative spots, Top30 metastatic spots, and Normal low-CAF spots. P values were calculated using the Wilcoxon rank-sum test. ****P < 0.0001; ns, not significant. **(J)** Box plot comparing metastasis score among the same three spot groups. ****P < 0.0001. **(K)** Heatmap showing pairwise distances among spatial features, including *ILF2*, *MIF, CDH1, VIM, SPP1,* proliferation-related genes, proliferation score, EMT score, immune score, angiogenesis score, TGF-β score, hypoxia score, and CAF score. Distances were calculated as 1 − Spearman’s correlation coefficient. Values range from 0 (proximal) to 2 (distal). Red indicates closer distances; blue indicates farther distances. *P < 0.05 for the underlying correlation. **(L)** Stacked bar plot showing the proportion of Lehmann subtypes (BL1, BL2, LAR, IM, MSL) in peripheral and central niches. P value was calculated using Fisher’s exact test (P < 0.001). **(M)** Box plot comparing UCell enrichment scores of individual Lehmann subtypes between peripheral and central niches. *P < 0.05, **P < 0.01, ***P < 0.001, ****P < 0.0001; ns, not significant. **(N)** Density plot showing the distribution of Lehmann subtypes along spatial pseudotime. LAR and BL1 were enriched at early pseudotime, with BL1 also showing a late peak, whereas IM, MSL, and BL2 were distributed at intermediate-to-late stages. **(O)** Dynamic changes in *ILF2*, proliferation, EMT, immune, tumor, CAF, hypoxia, and TGF-β signatures along spatial pseudotime. *ILF2*, proliferation, and tumor scores displayed U-shaped dynamics (initially decreasing and then increasing), whereas EMT, immune, CAF, and TGF-β scores displayed inverted U-shaped dynamics (initially increasing and then decreasing). Curves were fitted using LOESS regression. Statistical significance: Unless otherwise indicated, P values were calculated using the Kruskal–Wallis test or Wilcoxon rank-sum test. *P < 0.05, **P < 0.01, ***P < 0.001, ****P < 0.0001; ns, not significant.

The immune signature score was lower in central regions and higher in peripheral regions (P = 9.7 × 10⁻⁶; Fig. 6E-F). NK cells, CD8⁺ T cells, CD4⁺ T cells, DC_cDC2, and M2 macrophages were enriched in peripheral and non-tumor regions, whereas M1 macrophages were enriched in central regions (Fig. S5K-P, Fig. S6K-P). The CAF signature score was higher in peripheral regions (P < 2 × 10⁻¹⁶; Fig. 6G-H). At the spot level, SPP1 was highly expressed in central regions (P < 2 × 10⁻¹⁶; Fig. S5Q, Fig. S6Q). Given that Visium spots contain mixed cell populations, this central signal likely reflects contributions from non-malignant/hypoxic or myeloid niche components, whereas malignant-cell-intrinsic SPP1 was lower in ILF2-high cells (Fig. 4I-J). TGF-β scores were significantly higher in peripheral regions (P = 0.044), whereas angiogenesis scores showed a non-significant upward trend (angiogenesis P = 0.08; Fig. S5R-S, Fig. S6R-S); the hypoxia score was higher in central regions (P = 2.6 × 10⁻⁷; Fig. S5T, Fig. S6T).

Based on proliferation, metastasis, and CAF scores, we selected the Top 30 proliferative spots, Top 30 metastatic spots, and normal low-CAF spots (Fig. S6U). Spot-level comparisons confirmed that Top 30 proliferative spots showed higher proliferation scores and lower metastasis-associated signature scores than the other groups (Fig. 6I-J). Conversely, Top 30 metastatic spots exhibited higher metastasis-associated signature scores but lower proliferation scores, suggesting an uncoupling between proliferation and metastasis. Spatial proximity analysis showed that *ILF2* was spatially proximal to proliferation score and *CDH1*, and negatively correlated with the immune signature score, CD8⁺ T-cell signature score, CAF signature score, and metastasis-associated signature score (Fig. 6K).

Lehmann subtype signatures were mapped onto spatial sections (Fig. 6L-M, Fig. S6V). The proportion of Lehmann subtypes differed significantly between central and peripheral regions (Fisher’s exact test, P < 0.001; Fig. 6L), and UCell enrichment scores differed across niches (Fig. 6M). Spatially, spot pseudotime increased from the central to the peripheral compartment (Fig. S6W). Pseudotime trajectory analysis suggested that *ILF2*, proliferation, and tumor signature scores displayed U-shaped dynamics along pseudotime, whereas EMT, immune, CAF, and TGF-β signature scores displayed inverted U-shaped dynamics (Fig. 6O). Along spatial pseudotime, BL1 appeared to be enriched at early stages, whereas later stages exhibited a mixed composition of Lehmann subtypes (Fig. 6N); the M subtype was not detected in the spatial dataset. These findings suggest that cancer nests may progress from an *ILF2*-high, proliferation-dominant central state to an *ILF2*-low, immune/CAF-enriched peripheral state.

To validate these findings, we analyzed four additional independent TNBC Visium samples from GSE210616. The compartmentalized spatial gradient of *ILF2*, its positive correlation with proliferation signatures, and its negative correlation with immune and CAF signatures were consistently reproduced across validation samples (Fig. S7). In the two samples with sufficient subtype representation, the U-shaped dynamics of *ILF2*/proliferation and the inverse U-shaped dynamics of CAF/immune signatures were also reproduced (Fig. S7). These findings support the cancer nest spatial-temporal maturation model.

These spatial and pseudotime findings define a maturation trajectory from an *ILF2*-high central proliferative state to an *ILF2*-low peripheral immune/CAF-enriched state. In this model, the cancer nest evolves from an early, *ILF2*-high proliferative core (immune desert) to a mature, *ILF2*-low peripheral state enriched with immune cells and CAFs. This compartmentalized gradient provides the structural and spatial basis for the observed clinical paradoxes.

### 3.6 *MIF* shows compartment-specific distribution and *ILF2/MIF* classification stratifies clinical outcomes

Bulk transcriptomic analysis revealed two distinct immune phenotypes associated with *ILF2* expression: *ILF2*-high tumors exhibited an immune-desert phenotype, whereas *ILF2*-low tumors were characterized by immune exhaustion (Fig. 3C). Spatial profiling mapped this immune landscape onto the cancer nest architecture, showing lower immune signature scores in the central region and higher scores in the peripheral region (Fig. 6E-F). If *ILF2* defines the structural maturation axis of the cancer nest, we next sought to identify the critical immune factor that establishes the peripheral immune-evasive barrier, to complete the dual-axis (structural and immune) framework of our maturation model.

To identify tumor-derived secreted factors, we screened secreted immunomodulatory molecules that co-vary with *ILF2* in single-cell data. *MIF* was identified as a candidate factor associated with immune suppression. *MIF* expression differed significantly between *ILF2*-high and *ILF2*-low groups, and UMAP analysis revealed co-expression regions of *MIF* and *ILF2* (Fig. 7A-B). Pseudotime trajectory analysis suggested that *ILF2* expression decreased along the inferred maturation trajectory, whereas *MIF* exhibited an early peak followed by a decline, with the highest *MIF* levels observed in the early, *ILF2*-high stage (Fig. 7C).

**Figure 7.**
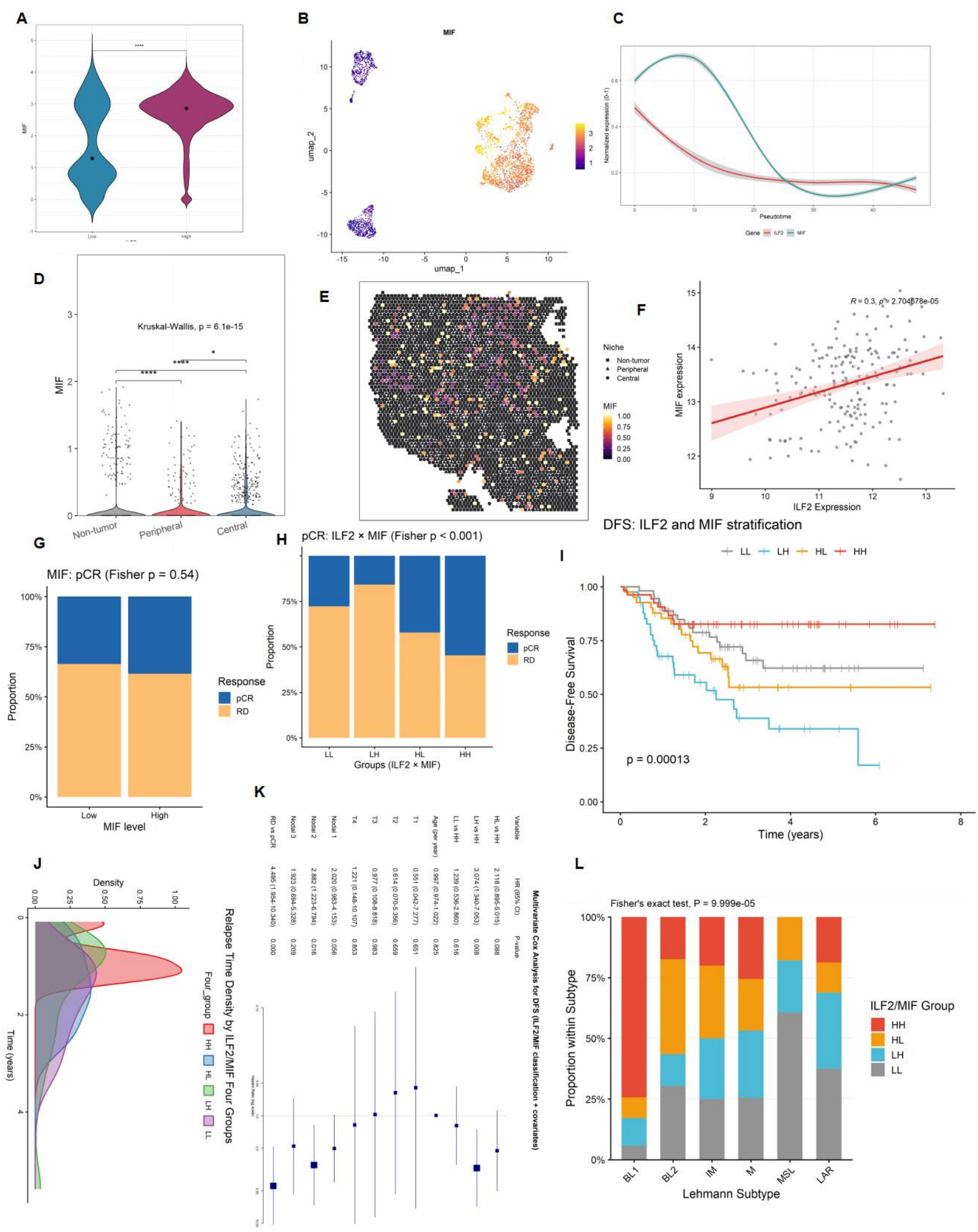
*MIF* exhibits compartment-specific distribution and the *ILF2*/*MIF* classification stratifies clinical outcomes in TNBC. **(A)** Violin plot of *MIF* expression in *ILF2*-high vs. *ILF2*-low malignant cells. **(B)** UMAP projection of *MIF* expression in malignant cells. **(C)** Pseudotime trajectory of *MIF* expression along the inferred maturation trajectory. **(D)** Violin plot comparing *MIF* expression across non-tumor, peripheral, and central niches. **(E)** Spatial spot plot showing *MIF* distribution across the tissue section. **(F)** Scatter plot showing the positive correlation between *ILF2* and *MIF* expression in the bulk cohort (Spearman correlation, R = 0.3, P = 2.7 × 10⁻⁵). **(G)** Stacked bar plot showing pCR rates stratified by *MIF* expression alone (P = 0.54). **(H)** Stacked bar plot showing pCR rates stratified by the *ILF2*/*MIF* four-group classification (P < 0.001). **(I)** Kaplan-Meier curves of DFS stratified by the *ILF2*/*MIF* four-group classification (log-rank P = 0.00013). **(J)** Density plot showing relapse time distribution across the four groups. The HH group peaked early, whereas the LH group displayed a protracted, late-recurring timeline. **(K)** Forest plot of multivariate Cox regression analysis for DFS, adjusted for age, T stage, N stage, and pathologic response. Hazard ratios (HRs) with 95% confidence intervals (CIs) are shown for the *ILF2*/*MIF* classification. LH vs. HH: HR = 3.074, 95% CI 1.340-7.053, P = 0.008; HL vs. HH: HR = 2.118, 95% CI 0.895-5.015, P = 0.088; LL vs. HH: HR = 1.239, 95% CI 0.536-2.860, P = 0.616. **(L)** Mapping of Lehmann subtypes onto the *ILF2*/*MIF* four-group classification. Stacked bar plot showing the distribution of the four *ILF2*/*MIF* groups within each Lehmann subtype. A highly significant association was observed (Fisher’s exact test, P < 0.0001), with BL1 predominantly enriched in the HH group and MSL/LAR enriched in the LL/LH groups. This confirms that the static Lehmann subtypes represent discrete snapshots along the dynamic *ILF2/MIF* maturation trajectory. Of note, the LL group (*ILF2*-low/*MIF*-low), despite harboring the highest metastasis score among all four groups (Fig. S8D), showed DFS comparable to the HH group, consistent with the prediction that **the** absence of *MIF*-mediated immune protection renders metastatic-seeded tumors vulnerable to immune surveillance. Statistical significance: Unless otherwise indicated, P values were calculated using the Wilcoxon rank-sum test, Kruskal–Wallis test, Fisher’s exact test, or log-rank test as appropriate. *P < 0.05, **P < 0.01, ***P < 0.001, ****P < 0.0001; ns, not significant.

Spatially, *MIF* exhibited a compartment-specific distribution across non-tumor, peripheral, and central niches (Kruskal–Wallis P = 6.1 × 10⁻¹⁵; Fig. 7D-E), with the highest levels in non-tumor tissue, followed by the central region, and the lowest levels in the peripheral region. M2 macrophages and CAFs were predominantly enriched in the non-tumor and peripheral regions, forming a stromal barrier. In spatial correlation analysis, *MIF* was positively correlated with proliferation-related signatures but negatively correlated with immune cell signatures, CAF score, and metastasis score (Fig. 6K). This raises the possibility that *MIF* may have dual cellular sources, with tumor cell-derived *MIF* in early-stage nests and stromal/myeloid-derived *MIF* in mature nests.

This sample-dependent spatial coupling is further supported by the correlation patterns of *MIF* across validation samples. In the spatial primary sample and validation sample GSM6433611, *MIF* showed a significant positive correlation with proliferation-related signatures (Fig. 6K; Fig. S7G). In contrast, in sample GSM6433595 (Fig. S7B), *MIF* tended to correlate with immune and CAF signatures rather than with proliferation. In samples GSM6433625 and GSM6433607 (Fig. S7K, S7L), the correlations of *MIF* with proliferation, immune, and CAF signatures were all weak. The sample-dependent variation in *MIF* correlation patterns may reflect differences in maturation stage composition across specimens, consistent with a stage-dependent dual-source switch of *MIF* rather than a fixed cellular origin. This dynamic switch of *MIF* sources, coupled with the gradual accumulation of CAFs, provides a critical temporal dimension for evaluating cancer nest maturation and patient prognosis. By tracking this ecological transition, we can better interpret the divergent recurrence kinetics, from early-peaking relapse in immature nests to the protracted, late-recurring timeline in mature nests. This transition offers a novel temporal axis for clinical risk stratification.

Multiplex immunofluorescence performed on one representative TNBC specimen provided preliminary in situ visual evidence supportive of this proposed dynamic shift. As shown in Supplementary Fig. S8I, an early-stage nest (Fig. S8I-b) exhibited an intact tumor core with sparse CAFs, where MIF was present both intra- and peri-tumorally, suggesting a tumor-derived autocrine pattern. In contrast, a mature invasive nest (Fig. S8I-c) displayed massive CAF accumulation, with MIF strongly co-localizing with Vimentin^+^ CAFs to initiate a dense stromal barrier. This spatial heterogeneity explains why *MIF* as a single biomarker fails to stratify patient outcomes (Fig. S8A).

To test whether our proposed cancer nest spatial-temporal maturation model can resolve these clinical paradoxes, we integrated the structural axis (*ILF2*) and the immune axis (*MIF*). Given their significant positive correlation in the bulk cohort (R = 0.3, P = 2.7 × 10⁻⁵; Fig. 7F) and synergistic interaction, we hypothesized that these two axes jointly define the cancer nest maturity. However, *MIF* expression alone failed to stratify patients by pCR status (Fisher’s exact test, P = 0.54; Fig. 7G) or DFS outcomes (log-rank P = 0.73; Fig. S8A), likely due to its dynamic spatiotemporal switch and the counterbalancing effects of its dual biological roles. Therefore, we sought to map this continuous maturation trajectory into distinct functional ecological niches by stratifying patients into four groups (HH, HL, LH, LL) according to the global median cutoffs of *ILF2* and *MIF* expression. Under our maturation model, these four functional niches are predicted to represent distinct ecological strategies. Specifically, we hypothesized that: (i) the LH group (*ILF2*-low/*MIF*-high), characterized by reduced proliferative drive coupled with a robust *MIF*-mediated immune shield, would exhibit the poorest prognosis; (ii) the HH group (*ILF2*-high/*MIF*-high), despite high *MIF* expression, would remain chemotherapy-sensitive due to the proliferative core; and (iii) the LL group (*ILF2*-low/*MIF*-low), although possessing high metastatic potential, would lack the *MIF*-mediated immune shield and thus be more susceptible to immune clearance, potentially yielding outcomes comparable to the HH group. In contrast to *MIF* alone, this *ILF2*/*MIF* four-group classification—reflecting distinct functional ecological niches—significantly stratified patients according to pCR rates (Fisher’s exact test, P < 0.001; Fig. 7H). This classification significantly stratified DFS outcomes, with the LH group showing the poorest prognosis and the HH group the most favorable (log-rank P = 0.00013; Fig. 7I), supporting the clinical utility of our maturation model in stratifying patient outcomes.

To explain this distinct prognosis, relapse density analysis revealed distinct temporal patterns (Fig. 7J): the HH group exhibited a sharp, early-peaking recurrence risk, whereas the LH group displayed a protracted, late-recurring timeline. This indicates that late, chemoresistant recurrences drive the poor long-term survival of the LH group. In multivariate Cox analysis adjusted for age, T stage, N stage, and pathologic response, the pathologic response remained the strongest independent predictor of poor DFS (HR = 4.495, 95% CI 1.954-10.340, P < 0.001). Importantly, the *ILF2*/*MIF* classification also remained independently associated with DFS (overall P = 0.015; LH vs. HH: HR = 3.074, 95% CI 1.340-7.053, P = 0.008; HL vs. HH: HR = 2.118, 95% CI 0.895-5.015, P = 0.088; LL vs. HH: HR = 1.239, 95% CI 0.536-2.860, P = 0.616; Fig. 7K). The non-significant difference between the LL and HH groups (P = 0.616) supports our hypothesis that high metastatic potential alone is insufficient to drive lethal recurrence without the MIF-mediated immune shield — a finding that underscores the “seed and soil” principle central to our model (Fig. S8D).

Moreover, our four-group system offers a unified ecological framework for existing classifications. Mapping the Lehmann subtypes onto our four-group system revealed a highly significant association (Fisher’s exact test, P < 0.0001; Fig. 7L). Specifically, BL1 was predominantly enriched in the HH group, whereas MSL and LAR were enriched in the LL and LH groups, indicating that the static subtypes represent discrete snapshots along our dynamic maturation trajectory. Beyond reinterpreting these molecular subtypes, this biological framework operates independently of anatomical staging. Consistent with this independence, the *ILF2*/*MIF* classification demonstrated no significant association with either nodal status (Fig. S8E) or tumor size (Fig. S8F), highlighting its ability to reflect biological risk beyond conventional TNM staging.

Single stromal markers such as CAF scores were associated with pCR (P = 0.003; Fig. S8B) but showed only a marginal association with DFS (P = 0.062; Fig. S8C). This limitation reflects the biological reality of the maturation model: while CAF accumulation primarily marks the terminal stromal state of mature nests, the combined *ILF2*/*MIF* axis reflects the full trajectory from an early proliferative core to the immune-evasive periphery, and provides a direct readout of cancer nest maturity. Finally, when TNBC subtypes were ranked by *MIF* expression level (MSL → BL2 → IM → LAR → M → BL1), *MIF*, *ILF2*, and EMT signature scores displayed distinct trends across subtypes (Fig. S8G).

## 4. Discussion

We integrated bulk transcriptomic screening, single-cell RNA sequencing, spatial transcriptomics, and clinical tissue validation. Cancer nest maturation involves structural remodeling in tumor cells and reprogramming of the immune microenvironment. These two processes are reflected in the expression patterns of *ILF2* and *MIF*. *ILF2* marks structural maturation; *MIF* marks immune maturation in space. The four-group classification derived from *ILF2* and *MIF* stratified TNBC patients into four functional niches. These niches differed in pCR and DFS, linking treatment response to recurrence risk.

TNBC remains a heterogeneous disease with variable treatment response [25–27]. Neoadjuvant chemotherapy achieves pCR in some patients, yet many of them still recur at distant sites. Others with residual disease remain in long remission [7]. This divergence has been linked to tumor heterogeneity, immune evasion, and stromal remodeling. No spatial model has yet integrated these three components [28,29]. Our data connect cancer nest architecture to immune state and to clinical outcome.

We hypothesize that cancer nest maturation depends on two factors. One is the proliferative program of tumor cells. The other is the balance between tumor cells and the immune microenvironment. Cancer nests may progress along a continuous trajectory with three maturation stages. These stages describe the maturation process; the four *ILF2*/*MIF* groups represent the expression states captured at biopsy.

Early-stage nests contain ILF2-high malignant cells that proliferate rapidly, maintain intact epithelial adhesion, and lie within minimal stroma. MIF comes from tumor cells, and the microenvironment is immune-desert; these nests respond well to chemotherapy and show high pCR rates. In the intermediate stage, ILF2 levels fall and tumor-derived MIF declines, while M2 macrophages and CAFs accumulate at the periphery and become the main MIF source. The microenvironment then shifts to an immune-excluded state. Mature nests contain *ILF2*-low cells that have undergone partial EMT, proliferate less, and lie behind a dense CAF barrier. Their immune microenvironment contains M2 macrophages, exhausted CD8⁺ T cells, and stromal MIF. This combination forms a stable niche that resists chemotherapy and is associated with poor DFS. This maps onto a central-peripheral architecture: central regions are enriched for *ILF2*-high proliferative cells with immune-desert features, whereas peripheral regions contain *ILF2*-low invasive cells, CAFs, M2 macrophages, and exhausted T cells. The *ILF2*/*MIF* classification marks where each patient sits along this continuum.

Studies in several cancers report that ILF2 promotes proliferation and the DNA damage response [30,31]. In TNBC, high ILF2 is associated with immunosuppression and poor prognosis [32]. This parallels the *ILF2*-RelB-GM-CSF-MDSC axis in prostate cancer [33]. Our finding that high ILF2 is linked to better DFS seems to contradict the poor prognosis reported previously. This discrepancy is probably due to treatment setting and ecological stage. In GSE25066, all patients received neoadjuvant chemotherapy. In this setting, high ILF2 mainly marks an early cancer nest core with rapid proliferation and sparse stroma. Such tumors are sensitive to chemotherapy, and their better DFS is largely explained by the higher pCR rate, consistent with our mediation analysis. In unselected or advanced cohorts, ILF2-related immune suppression may instead dominate. The prognostic meaning of ILF2 therefore depends on its spatial-temporal context. Our findings extend these observations by linking ILF2 to the structural maturation of cancer nests. TNBC shows intratumoral spatial heterogeneity. Regions differ in proliferation, immune infiltration, and stromal composition [34,35]. In our model, central and peripheral regions correspond to early and mature states, respectively. Spatial pseudotime analysis suggested U-shaped dynamics for *ILF2* and proliferation, and inverse U-shaped dynamics for EMT, immune, and CAF signatures. This pattern indicates that the tumor growth pattern within the ecological niche may not be strictly linear; instead, it likely alternates between proliferative states and invasive or immune-remodelled states. This hypothesis requires longitudinal validation, because pseudotime is only a computational inference.

tumor immune microenvironment remodeling involves a shift from active to passive immune evasion. In early nests, ILF2-high cells may secrete MIF. This excludes CD8⁺ T cells, consistent with an active immune evasion mechanism. In vivo studies support this. tumor-derived MIF attenuates immunogenic cell death and inhibits CD8⁺ T cell and dendritic cell activation [36]. MIF overexpression also promotes tumor growth, stromal remodeling, and metastasis [37].

Within the stromal/myeloid niche of mature tumors, SPP1—particularly when derived from SPP1⁺ macrophages and CA9⁺ CAFs—promotes CAF activation and recruitment [38]. CA9⁺ CAFs and SPP1⁺ macrophages co-localize and form a stromal-myeloid axis that excludes and exhausts CD8⁺ T cells [39,40]. SPP1⁺ macrophages also promote ECM-remodeling CAFs, establishing an immunosuppressive axis [41]. During early maturation, tumor cells mainly secrete MIF. This establishes a stable immunosuppressive microenvironment that supports their rapid proliferation. As nests grow and mature, the main source of MIF shifts from tumor cells to CAFs and M2 macrophages at the periphery [40,42]. Although direct evidence in TNBC is limited, CAFs and M2 macrophages are major MIF sources in other malignancies [43,44]. This passive evasion involves immune exclusion and T-cell exhaustion. Both features are linked to chemoresistance and poor DFS.

This dual-source switch explains why *MIF* alone fails to stratify patients by pCR or DFS. Early tumor-derived MIF tracks with a proliferative, chemosensitive phenotype. Late stromal-derived MIF tracks with an immune-excluded, chemoresistant state. These opposing effects counterbalance each other when *MIF* is assessed as a single marker (Fig. 7G and Fig. S8A). This dual-source model may also clarify why CAF scores link to pCR but not DFS. CAFs may be one stromal component of mature nests, and their prognostic value may depend on context. This stromal/myeloid SPP1 axis should be distinguished from malignant-cell-intrinsic SPP1, which was lower in ILF2-high malignant cells in our single-cell analysis (Fig. 4I-J).

Representative mIF images showed that MIF co-localizes with Vimentin⁺ CAFs at the periphery of Pan-CK⁺ tumor cells. This pattern is consistent with the proposed switch, but systematic quantification is still needed. *ILF2*-high and *ILF2*-low nests show opposing immune phenotypes: immune desert versus exhaustion. This switch may explain both. These interpretations remain hypothesis-generating.

We hypothesized that early nests depend on autocrine immunosuppressive signaling. We identified MIF as a candidate. MIF is a pleiotropic cytokine that modulates immunity and suppresses cytotoxic T cells [45–47]. High MIF tracks with poor prognosis and immunotherapy resistance [47,48]. In our study, *MIF* was upregulated in *ILF2*-high malignant cells and showed a compartment-specific distribution. This pattern suggests that immune suppression is spatially constrained and stage-dependent. How ILF2 and MIF expression are linked remains unclear.

This maturation model addresses the pCR-DFS divergence. Early immature nests have high proliferation and an immune-desert microenvironment, with minimal stromal barrier. These features contribute to high chemotherapy sensitivity and pCR. Mature nests show suppressed proliferation, EMT, and dense CAF barriers. Immune exhaustion in these nests leads to reduced responsiveness and poor survival. Studies report that SPP1⁺ macrophages interact with tumor cells via SPP1-CD44 interactions to induce chemoresistance [29,49]. This effect is restricted to resistant nests. pCR mainly reflects early nest features, whereas DFS mainly reflects mature nest remodeling and exhaustion. The divergence therefore maps onto different stages along the maturation continuum.

The LL group (*ILF2*-low/*MIF*-low) had the highest metastasis score (Fig. S8D), yet its DFS did not differ significantly from the HH group (P = 0.616 in multivariate Cox analysis). It was also better than the LH group. Our dual-source MIF model accounts for this seed-and-soil paradox [50]. Both groups have high metastatic potential (the seeds), but the LL group lacks the MIF shield. LL cells are vulnerable to immune clearance during slow proliferation, consistent with their lower immune evasion capacity (Fig. S8D). The LH group, in contrast, has a dual-source MIF barrier. Its metastatic seeds remain dormant and eventually emerge as late-recurring clones [51]. The HH group showed an early recurrence peak, whereas the LH group had a long-tail recurrence timeline (Fig. 7J). pCR alone reflects clearance of the proliferative core. The MIF-mediated immune shield, in contrast, shapes the long-term fate of residual micrometastases [52].

The maturation model also has prognostic value beyond conventional TNM staging. TNM staging remains the gold standard, but it does not fully reflect the heterogeneity of treatment response [53–55]. Some small tumors may contain highly mature nests with established immunosuppression and strong metastatic potential. Some large tumors may still contain early nests with high proliferation and low metastatic potential, and these nests are more sensitive to chemotherapy. The *ILF2*/*MIF* classification may therefore add a biological dimension to TNM staging (Fig. S8E, S8F).

The Lehmann classification has shaped how TNBC heterogeneity is viewed. It relies on static bulk snapshots and has limited power for long-term prognosis. Our *ILF2*/*MIF* model distils the tumor ecosystem into two axes: proliferation (*ILF2*) and immune evasion (*MIF*). It tracks how cancer nests change over time. Relapse density curves for the Lehmann subtypes showed that BL1 peaked early, whereas LAR and MSL had protracted timelines (Fig. S8H). These patterns are consistent with subtypes representing discrete snapshots along the maturation trajectory. Different spatial archetypes recently identified in TNBC [56] may represent cancer nests stalled at distinct stages of this continuous maturation trajectory. Compared with the six-subtype system, our two-gene, four-group transcriptional classifier is simpler and can be assessed using bulk transcriptomic data, with potential for future adaptation to routine immunohistochemistry. However, we acknowledge that this interpretation is based on cross-sectional data and computational trajectory inference, and direct evidence linking subtype identity to inferred maturation stages remains to be established.

The maturation program may be conserved across epithelial malignancies. TNBC is a useful model because it lacks targeted therapies, providing a relatively clear window to observe ecological evolution under chemotherapy pressure. In five additional TCGA cancer types (CESC, ESCA, HNSC, LUAD, LUSC), *ILF2* correlated with proliferation, metastasis, and immune signatures; CAF and *MIF* signatures were also correlated with *ILF2* (Fig. S9). This pattern is consistent with a conserved program across epithelial tumors, not a TNBC-specific effect. Our pan-cancer analysis was limited to five epithelial malignancies because of data availability. This conserved *ILF2*-associated pattern still requires validation in other cancer types with spatial transcriptomic data.

This classifier could inform patient management in two ways. Our four-group classification could help identify patients who achieve pCR but remain at high recurrence risk (particularly the LH group), as well as those unlikely to respond to standard chemotherapy. The *ILF2*-*MIF* axis is a candidate therapeutic target. *MIF* inhibitors or ILF2-targeting agents could be tested in further studies.

Collectively, our proposed spatial-temporal maturation model of cancer nests—built upon distinct tumor functional ecological niches—overcomes the limitations of conventional single-target investigations. It provides a comprehensive, dynamic, three-dimensional and panorama-oriented perspective to dissect the intricate interplay among tumor proliferation, invasion, stromal remodeling and immune evasion, and offers an observable and verifiable theoretical framework for developing systematic, multi-modal therapeutic strategies to overcome tumor recurrence and drug resistance.

## 5. Limitations

First, the datasets came from independent public cohorts and a single-center retrospective validation cohort. Batch effects and selection bias cannot be excluded. Gene screening involved multiple comparisons without correction, so the findings are exploratory.

Second, it remains unclear whether *ILF2* and *MIF* actively mediate or merely mark cancer nest maturation. Our multi-omics data show strong spatial associations, but direct functional evidence for a causal role is lacking. Their roles should therefore be interpreted as spatial markers of the ecological niche, not confirmed mechanistic drivers. Nonetheless, the model generates testable predictions about MIF source switching and treatment response, which are open to experimental validation in independent work.

Third, the mediation analysis was exploratory and approximate, due to the non-linearity of the Cox model.

Fourth, the maturation trajectory was inferred from cross-sectional data using predefined parameters. Different parameter settings might alter this inferred trajectory.

Fifth, systematic quantification of mIF spatial co-localization is not yet complete. This will be addressed in further work.

Sixth, whether the classifier applies to other subtypes or clinical settings remains open. The relationship between *MIF* mRNA and protein levels also remains unresolved.

Seventh, our study defines four functional ecological niches. Their full functional characterization is limited by the resolution of bulk and spatial transcriptomics. Intercellular crosstalk, metabolic reprogramming and specific molecular dependencies within each niche were not resolved in this work. Higher-resolution spatial multi-omics and dedicated in vitro models would be needed to address these questions, which are beyond the scope of the current study.

## 6. Conclusions

Despite these limitations, based on the distinct functional ecological niches within tumors, we established a spatial-temporal maturation model. Building upon this framework, we further derived an *ILF2*/*MIF* dual-axis classifier for TNBC. Ultimately, whereas traditional pathology characterizes individual cells on a slide, our ecological model depicts the “battlefield.” The *ILF2*/*MIF* classifier captures this dynamic equilibrium of “struggle and compromise” between tumor proliferation and immune surveillance. It is this evolutionary transition—from an active proliferative state to a stalemated, immune-excluded periphery—that fundamentally dictates late recurrence and chemoresistance in TNBC patients. A schematic summary of this spatial-temporal maturation trajectory and the clinical stratification of the four functional ecological niches is provided in Figure 8.

**Figure 8.**
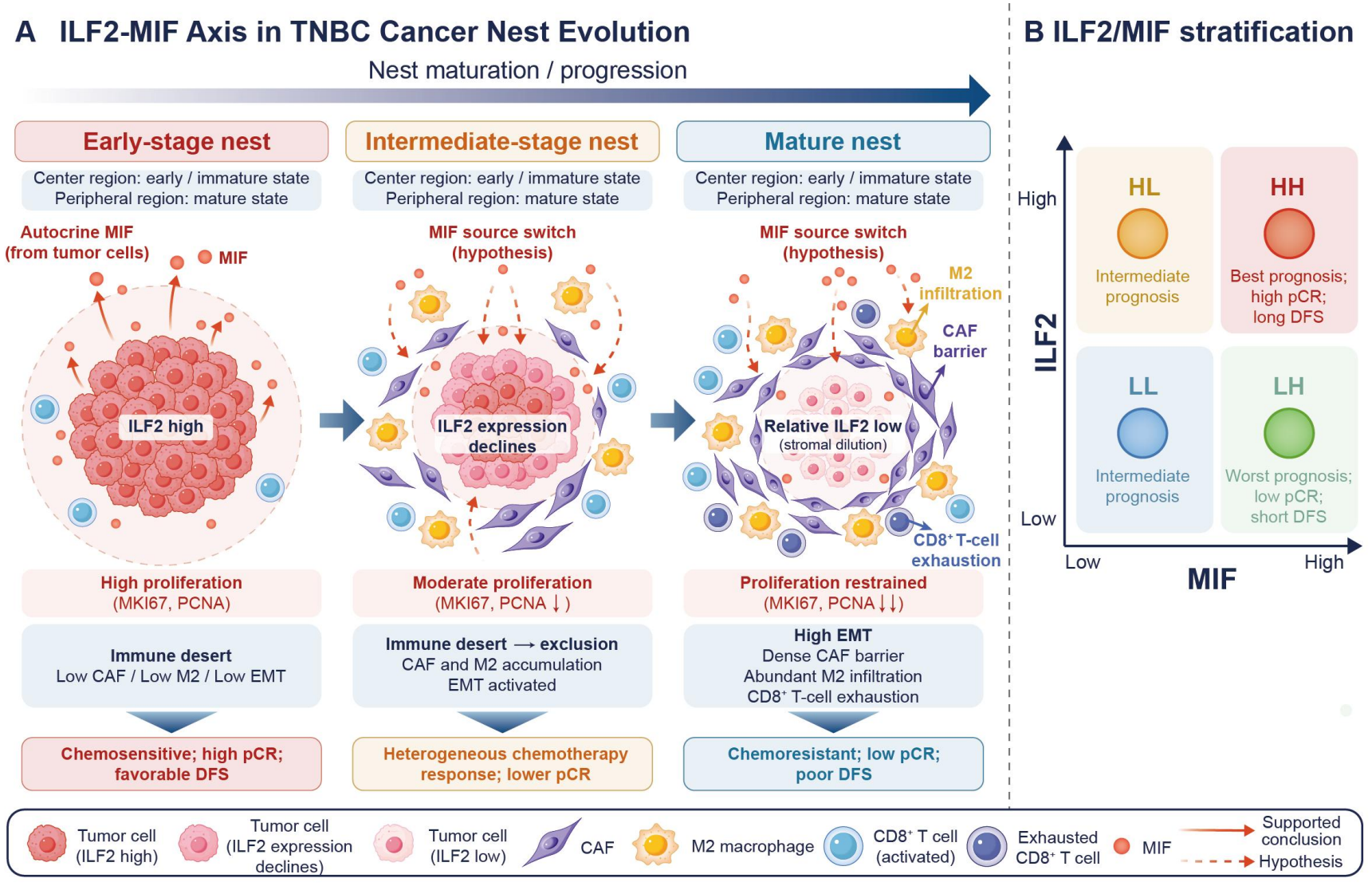
Schematic illustration of the *ILF2*/*MIF* temporal maturation model and clinical stratification in TNBC. **(A)** The cancer nest maturation trajectory from early to mature stages. The schematic depicts changes in cancer cells (*ILF2* expression), MIF sources (autocrine vs. stromal-derived), and the tumor microenvironment (CAF accumulation, M2 infiltration, and T-cell exhaustion). The corresponding functional and clinical features (proliferation, EMT, immune status, and chemotherapy response) for each stage are summarized below. Solid arrows represent supported conclusions, and dashed arrows represent proposed hypotheses. **(B)** The *ILF2*/*MIF* four-group classification based on the median expression of *ILF2* (y-axis) and *MIF* (x-axis). The diagram shows the predicted prognosis, pCR rate, and DFS for the HH, HL, LH, and LL groups.

## Ethics approval and consent to participate

This retrospective study was approved by the Ethics Committee of the Affiliated Hospital of Qingdao University. The requirement for informed consent was waived due to the retrospective nature of the study. All patient data and specimens were fully anonymized. The study was performed in accordance with the Declaration of Helsinki.

## Consent for publication

Not applicable.

## Availability of data and materials

The datasets generated and/or analyzed during the current study are available in the GEO repository, including bulk transcriptomic data (GSE25066), single-cell RNA-seq data (GSE176078), and spatial transcriptomic data (GSE252176 and GSE210616). Additionally, pan-cancer data were obtained from The Cancer Genome Atlas (TCGA) via the UCSC Xena browser (https://xenabrowser.net/). All other data and materials are available from the corresponding author upon reasonable request.

## Authors’ contributions

**Zhen Wang**: Conceptualization, methodology, formal analysis, data visualization, writing - original draft.

**Baohua Jing**: Pathological review.

**Qinglin Wang:** Clinical information collation.

**Congying Lu, Qin Sun**: Literature retrieval, reference management.

**Liang Cheng, Weidong Xin**: Supplementary table arrangement, figure label checking.

**Suohui Zhang, Song Han, Jingbao Zhang**: Manuscript formatting review, administrative coordination.

**Bin Kong**: Resources, supervision, writing - review & editing.

All authors read and approved the final manuscript.

## Acknowledgements

We sincerely thank the patients for their invaluable contributions to this study. We are also grateful to the pathologists at the Department of Pathology, Affiliated Hospital of Qingdao University, for their assistance with tissue specimen management. Furthermore, we acknowledge Guoqiang Liu, Shiwei Wang and Zeguo Wang from Servicebio for their technical support with immunohistochemistry (IHC), multiplex immunofluorescence (mIF) staining and image acquisition.

## Declaration of generative AI and AI-assisted technologies in the writing process

During the preparation of this work, the authors used DeepSeek to refine the English language, assist with manuscript structuring, and provide programming syntax assistance for the bioinformatics analysis based on the authors’ conceptual design. The core research concept and analytical framework were developed entirely by the authors. All outputs from the AI tool were carefully checked and edited by the authors, who bear full responsibility for the final manuscript.

