## Supplementary Materials for "Spatial multi-omics reveals a spatial-temporal maturation model of cancer nests and stratifies clinical outcomes in triple-negative breast cancer"

### Supplementary Methods

#### Supplementary Methods 1: Bulk transcriptomic (microarray) data processing

Raw gene expression and matched clinical data were downloaded from GEO under accession number GSE25066 [1]. The dataset contained pre-normalized gene expression values (quantile-normalized, $\log_2$-transformed) generated on the Affymetrix Human Genome U133A Array (GPL96) platform. Samples were filtered to retain 189 patients with PAM50 basal-like breast cancer. PAM50 molecular subtyping was applied to assign intrinsic molecular subtypes using the R package genefu (v2.18.1) with the PAM50 signature [2]. All patients received standard neoadjuvant chemotherapy. Pathological complete response (pCR) was defined as the absence of residual invasive carcinoma in the breast after neoadjuvant treatment. Matched clinical variables including age, nodal status, pCR, and disease-free survival (DFS) information were extracted. The pre-normalized gene expression matrix and corresponding clinical data were used for subsequent correlation analysis, gene signature scoring, and construction of prognostic and predictive models.

#### Supplementary Methods 2: Single-cell RNA-seq data processing

Single-cell RNA-seq data were obtained from GEO under accession number GSE176078 [3]. The raw count matrix, gene list, cell barcodes, and cell metadata were downloaded and imported into R (v4.4.1). A Seurat object was constructed using the sparse count matrix (Seurat v4.1.0) [4]. The percentage of mitochondrial reads per cell was calculated using the PercentageFeatureSet function. Cells were subjected to quality control filtering, retaining cells with 200–7000 detected genes and mitochondrial gene proportion below 20%. After quality control, gene expression normalization, variable feature identification, and data scaling were performed, with mitochondrial gene percentage regressed out. Principal component analysis (PCA) was conducted, and the top 20 principal components were used for nearest-neighbor finding, cell clustering (resolution = 0.6), and uniform manifold approximation and projection (UMAP) dimensional reduction. Epithelial cells were identified based on positive expression of epithelial markers including *EPCAM, KRT8, KRT18, and KRT19* [5]. The epithelial cell subset was re-clustered and re-projected into UMAP space. Among the 26 breast cancer samples in GSE176078, 10 TNBC samples were retained according to clinical annotations, yielding 9,688 TNBC epithelial cells. An interferon (IFN) stress signature score was calculated for each cell using the UCell R package (v2.10.1), based on a custom-curated gene set including *ISG15, IFI6, IFI27, MX1, MX2, STAT1, IRF7, OAS1, OAS2, and OAS3* [6]. Cells with IFN stress scores above the 80th percentile of the epithelial cell population were annotated as high-stress cells (n = 1,938) and excluded from downstream analysis to avoid stress-associated transcriptional artifacts. CopyKat (v1.2.5) was applied to infer aneuploid malignant cells, and only aneuploid malignant cells without high IFN stress were retained for downstream analysis, yielding 4,131 malignant cells [7]. For the filtered malignant tumor cell population, normalization, variable feature detection, and data scaling were performed. Principal component analysis (PCA) was implemented with 30 principal components computed. The top 20 PCs were used for nearest-neighbor detection, cell clustering (resolution = 0.5), and UMAP dimensional reduction. Pseudotime inference was performed using the Slingshot R package (v2.10.0) on the UMAP embedding of malignant cells, with the highest-proliferation cluster as the starting point [8].

#### Supplementary Methods 3: Spatial transcriptomics data processing

Spatial transcriptomics data were obtained from GEO under accession number GSE252176 (sample: GSM7996201), generated on the 10× Genomics Visium platform [9]. For external validation, four additional TNBC Visium samples (GSM6433595, GSM6433611, GSM6433625, and GSM6433607) were obtained from GSE210616 [10]. The filtered UMI count matrix (matrix.mtx), barcode list (barcodes.tsv), feature list (features.tsv), tissue position file (tissue_positions.csv), and scale factor file (scalefactors_json.json) were downloaded and imported into R. A Seurat object was constructed using CreateSeuratObject (min.cells = 3), followed by normalization using NormalizeData. Only spots with in_tissue = 1 were retained. Spatial coordinates were computed by multiplying pixel coordinates with the tissue scale factor and integrated into the Seurat object metadata for downstream spatial visualization and analysis. The same processing pipeline was applied to the four validation samples. To avoid subjective manual annotation, spatial compartments were assigned in a data-driven manner. A tumor signature score was calculated for each spot as the mean expression of the combined HALLMARK_APICAL_JUNCTION and HALLMARK_G2M_CHECKPOINT gene sets. Spots with tumor signature scores above the global median were designated as tumor-enriched spots, while the remaining spots were designated as non-tumor spots. Among tumor-enriched spots, the Euclidean distance from each spot to the nearest non-tumor spot was calculated using a k-nearest neighbor approach. Tumor spots within the lowest 25th percentile of this distance were defined as peripheral, and the remaining tumor spots were defined as central. The same UCell gene sets used for single-cell analysis (proliferation, metastasis, immune, angiogenesis, hypoxia, TGF-β, and Lehmann subtype signatures) were applied to spatial transcriptomic data for signature scoring. Inter-compartment comparisons across central, peripheral, and non-tumor compartments were performed using the Kruskal–Wallis test or Wilcoxon rank-sum test, as appropriate. Spearman’s rank correlation analysis was used to evaluate the associations between *ILF2*, *MIF* expression and spatial features across spots. Pseudotime trajectory analysis of spatial spots was performed using the Slingshot R package on the UMAP embedding, with BL1 cluster as the starting point. Spatial gene expression visualization was performed using SpatialFeaturePlot [11]. All spatial transcriptomic analyses were implemented using Seurat (v4.1.0), UCell, Slingshot, and tidyverse packages in R.

#### Supplementary Methods 4: Candidate gene screening

For each gene, expression values were dichotomized at the median into high and low groups. All gene expression dichotomization cutoffs were predefined based on cohort median values without post-hoc optimization. DFS-associated genes were identified using the log-rank test. Genes with $P < 0.05$ were considered significantly associated with DFS, yielding 666 genes.

pCR-associated genes were identified using Fisher’s exact test or chi-square test, depending on the minimum expected cell count. Genes with $P < 0.01$ were considered significantly associated with pCR, yielding 163 genes. The intersection of the two gene lists yielded 47 candidate genes. To prioritize candidate genes, we focused on two core criteria: pCR predictive significance and TNBC molecular subtype specificity. DFS was not used as a prioritization criterion, as it may be confounded by nodal status and other clinical variables. pCR significance was assessed using Fisher’s exact test or chi-square test P values. TNBC subtype specificity was assessed using one-way ANOVA across the six Lehmann subtypes (BL1, BL2, IM, M, MSL, LAR). A composite rank score was defined as the sum of the individual ranks of pCR association significance and TNBC subtype specificity: Composite rank = rank(P_pCR) + rank(P_ANOVA). *ILF2* ranked first among all 47 candidates (rank_pcr = 4, rank_anova = 2; composite = 6). No other gene achieved a composite rank below 10.

#### Supplementary Methods 5: *MIF* screening in single-cell data

Malignant cells were stratified into *ILF2*-high and *ILF2*-low groups according to the global median of *ILF2* expression across all malignant cells. Differential expression analysis was performed using the Wilcoxon rank-sum test (FindMarkers function, min.pct = 0.1, logfc.threshold = 0.25). Genes with adjusted $P < 0.05$ and $|\log_2 \text{ fold change}| > 0.25$ were considered significantly differentially expressed. Spearman correlation analysis was then performed between *ILF2* and each significantly upregulated gene, and genes with positive correlation (rho > 0, $P < 0.05$) were retained. These genes were further intersected with a custom-curated list of secreted immunomodulatory factors (including *MIF, TGFB1, TGFB2, TGFB3, IL10, CSF1, VEGFA, LGALS1, TNFSF15, CXCL1, CXCL2, CXCL8, CXCL17, CCL2, and CCL5*) [12–14]. This analysis yielded two candidate genes: *MIF* and *CXCL2*. *MIF* was selected for downstream analysis based on its stronger positive correlation with *ILF2* (rho = 0.32 vs rho = 0.14), its more significant differential expression (adjusted $P = 7.43 \times 10^{-109}$ vs $9.97 \times 10^{-18}$), and its established role as a master regulator of immunosuppression in the tumor microenvironment.

#### Supplementary Methods 6: *ILF2/MIF* four-group classification

To capture the co-expression status of *ILF2* and *MIF*, patients were stratified into four groups based on the global median expression of each gene: HH (*ILF2*-high/*MIF*-high), HL (*ILF2*-high/*MIF*-low), LH (*ILF2*-low/*MIF*-high), and LL (*ILF2*-low/*MIF*-low). The median cutoffs were determined based on the expression distribution within the GSE25066 bulk cohort. This grouping strategy directly reflects the co-expression pattern of the two genes, consistent with our hypothesis that *ILF2* and *MIF* jointly define the cancer nest maturation state.

#### Supplementary Methods 7: Gene-signature scoring

All single-sample gene signature scores were calculated using the UCell R package (v2.10.1). The following gene sets were retrieved from MSigDB (Hallmark collection): G2M checkpoint (proliferation), DNA repair, mitotic progression, E2F targets (*PCNA*-E2F targets), epithelial-mesenchymal transition (EMT/metastasis), hypoxia, angiogenesis, TGF-β signaling, and allograft rejection (immune status) [15]. Gene sets for CAF, M1-macrophage, M2-macrophage, $CD4^+$ T cells, $CD8^+$ T cells, NK cells, and cDC2 dendritic cells were custom-curated based on previously published literature. The six Lehmann TNBC subtype signatures (BL1, BL2, IM, M, MSL, LAR) were imported from the published lehmann_signatures.R resource and quantified via UCell [16,17]. Lehmann subtypes were assigned using the TNBCtype balanced scoring algorithm for bulk transcriptomic data, whereas UCell scoring was used for single-cell and spatial transcriptomic data, given the sparsity and mixed-cell composition of these datasets. Specifically, for the bulk transcriptomic data, the ImmuneScore and StromalScore were calculated using the UCell algorithm, and tumor purity was estimated based on the normalized combined stromal and immune scores, approximating the ESTIMATE methodology. Complete gene lists for all custom signatures are provided in Supplementary Table 1.

#### Supplementary Methods 8: Correlation and group-comparison analyses

Correlations between gene expression and signature scores were assessed using Spearman correlation tests across bulk, single-cell, and spatial datasets. Inter-group comparisons were performed using the Wilcoxon rank-sum test or Kruskal–Wallis test, as appropriate. P values were adjusted for multiple testing using the Benjamini–Hochberg method where applicable [18].

#### Supplementary Methods 9: Construction of prognostic and predictive models

A prognostic model for DFS was constructed using univariate and multivariate Cox proportional hazards regression [19]. Candidate predictors included *ILF2* expression, age, T stage, N stage, AJCC stage, and pathologic response. Variables with $P < 0.05$ in univariate analysis were entered into multivariate analysis. The proportional hazards assumption was validated using Schoenfeld residuals. A nomogram integrating *ILF2* expression, nodal status, and pathologic response was constructed for 5-year DFS prediction. Model discrimination was quantified by the C-index and time-dependent ROC curves. Calibration curves and decision curve analysis were performed as described.

Patients were stratified into high- and low-risk groups by the derived risk score, and Kaplan–Meier survival curves were compared using the log-rank test. Mediation analysis was performed using the Sobel test, with pCR as the mediator and *ILF2* expression as the exposure, adjusting for nodal status and T stage. Based on the bulk transcriptomic dataset (GSE25066), a predictive model for neoadjuvant pCR was constructed, with pathological response (pCR versus residual disease, RD) defined as the binary endpoint. Univariate logistic regression was performed to screen candidate predictors, including age, N stage, T stage, *MKI67*, and *ILF2* expression. Variables with $P < 0.05$ in univariate analysis were entered into multivariate logistic regression. A nomogram was constructed using the rms package. Model performance was assessed using ROC-AUC curves (with DeLong tests for pairwise AUC comparison), calibration curves (with 200 bootstrap resamples for internal validation), and decision curve analysis.

#### Supplementary Methods 10: Patients and immunohistochemistry

Fifty-four archived formalin-fixed paraffin-embedded (FFPE) triple-negative breast cancer (TNBC) core needle biopsy specimens, collected between 2020 to 2024, were retrospectively enrolled in this study. Immunohistochemical (IHC) staining was performed to detect the protein expression of ILF2 and E-cadherin in all 54 cases, and paired E-cadherin-positive and E-cadherin-negative regions were identified in 28 cases for regional comparison. Clinical Ki-67 proliferation indices were retrospectively retrieved from original diagnostic pathological reports of the Affiliated Hospital of Qingdao University and incorporated into subsequent clinical association analyses. Briefly, FFPE tissue sections were deparaffinized in xylene and rehydrated through a graded ethanol series. Antigen retrieval was performed using Tris-EDTA buffer (pH 8.0) at 100 °C for 15 min. Endogenous peroxidase activity was blocked with 3% hydrogen peroxide at room temperature. Tissue sections were incubated overnight at 4 °C with primary antibodies targeting ILF2 (Proteintech, 14714-1-AP, 1:200 dilution) and E-cadherin (Servicebio, GB15868, 1:1000 dilution). After incubation with S-vision polymer anti-rabbit or anti-mouse secondary antibodies (Servicebio), sections were visualized using DAB chromogen, counterstained with hematoxylin, dehydrated, cleared, and permanently mounted for microscopic observation. All IHC-stained slides were digitally scanned using a whole-slide imaging system (LG-S80, Servicebio). Quantitative analysis of immunohistochemical signals was performed using Saiviewer digital image analysis software (Servicebio). Two compartment-specific integrated optical density (IOD) metrics were defined to quantify regional ILF2 protein abundance: nuclear/perinuclear IOD (NPN-IOD) and cytoplasmic IOD (CPN-IOD), which separately reflected ILF2 protein levels in nuclear/perinuclear and cytoplasmic compartments of tumor cells. For inter-patient comparison, five representative tumor regions were randomly selected from each ILF2-stained section. The mean IOD value across the five fields was calculated as the final patient-level ILF2 protein abundance. These patient-averaged IOD values were used for statistical association analyses with clinical variables, including Ki-67 index and pathological complete response (pCR) status. For intra-specimen paired comparison, 28 cases contained spatially distinct E-cadherin-positive and E-cadherin-negative tumor regions within the same biopsy section. According to E-cadherin staining patterns, corresponding regional areas were manually delineated, and ILF2 IOD values were quantified separately in paired E-cadherin-positive and E-cadherin-negative regions from the same section. The remaining 26 cases lacked paired E-cadherin-positive and E-cadherin-negative regions and were thus excluded from this intra-specimen paired analysis.

#### Supplementary Methods 11: Multiplex immunofluorescence (mIF) staining and image analysis

Multiplex immunofluorescence was performed on formalin-fixed paraffin-embedded (FFPE) TNBC tissue sections using a tyramide signal amplification (TSA)-based sequential staining protocol. To visualize the spatial relationship between tumor cells, cancer-associated fibroblasts (CAFs), and MIF, a four-marker panel was applied sequentially: anti-Pan-CK (Servicebio, GB152053, 1:14000), anti-Vimentin (Servicebio, GB150299, 1:250), and anti-MIF (Proteintech, 20415-1-AP, 1:1000). Nuclei were counterstained with DAPI (Servicebio, G1012).

Briefly, after deparaffinization in xylene and rehydration through graded ethanol, antigen retrieval was performed using EDTA (pH 9.0) for 15 min. Endogenous autofluorescence was quenched using a fluorescence quencher for 20 min. The sections were then blocked with 3% BSA for 30 min at room temperature. For each cycle, sections were incubated with the primary antibody overnight at 4°C, followed by an HRP-conjugated secondary antibody (Servicebio) for 50 min and a specific TSA fluorophore for 10 min. After each cycle, the sections were treated with an antibody stripping buffer at 37°C to remove antibody complexes, allowing for the next round of staining. Finally, nuclei were counterstained with DAPI, and slides were mounted with an anti-fade mounting medium.

Whole-slide images were captured using a digital slide scanner (LG-S80, Servicebio) and processed using the associated Saiviewer software to evaluate the spatial co-localization of MIF with Vimentin$^+$ CAFs at the tumor margin, as well as to visualize the distinct spatial patterns of MIF across different cancer nest maturation stages.

#### Supplementary Methods 12: Statistical analysis

All statistical analyses were performed in R (v4.4.1). Inter-group comparisons were conducted using the Wilcoxon rank-sum test or Kruskal–Wallis test, as appropriate. Correlations were assessed using Spearman correlation. Fisher’s exact test was used for categorical comparisons of pCR rates. Survival analyses were performed using Cox proportional hazards regression (with the proportional hazards assumption validated by Schoenfeld residuals) and the Kaplan–Meier method with the log-rank test. Model discrimination was assessed using the C-index (via survival) and time-dependent ROC (via timeROC) [20]. Nomograms and calibration curves were constructed using rms [21]. Decision curve analysis was performed using dcurves [22]. Mediation analysis was performed using the Sobel test (mediation package) [23]. The Benjamini–Hochberg FDR correction was specifically applied to differential expression analysis and multiple inter-group comparisons. For multiplex immunofluorescence data, spatial co-localization and morphological evaluations were implemented to assess the spatial relationship between MIF and Vimentin+ CAFs at the tumor margin. A two-tailed P value $< 0.05$ was considered statistically significant.

#### Supplementary Figure Legends

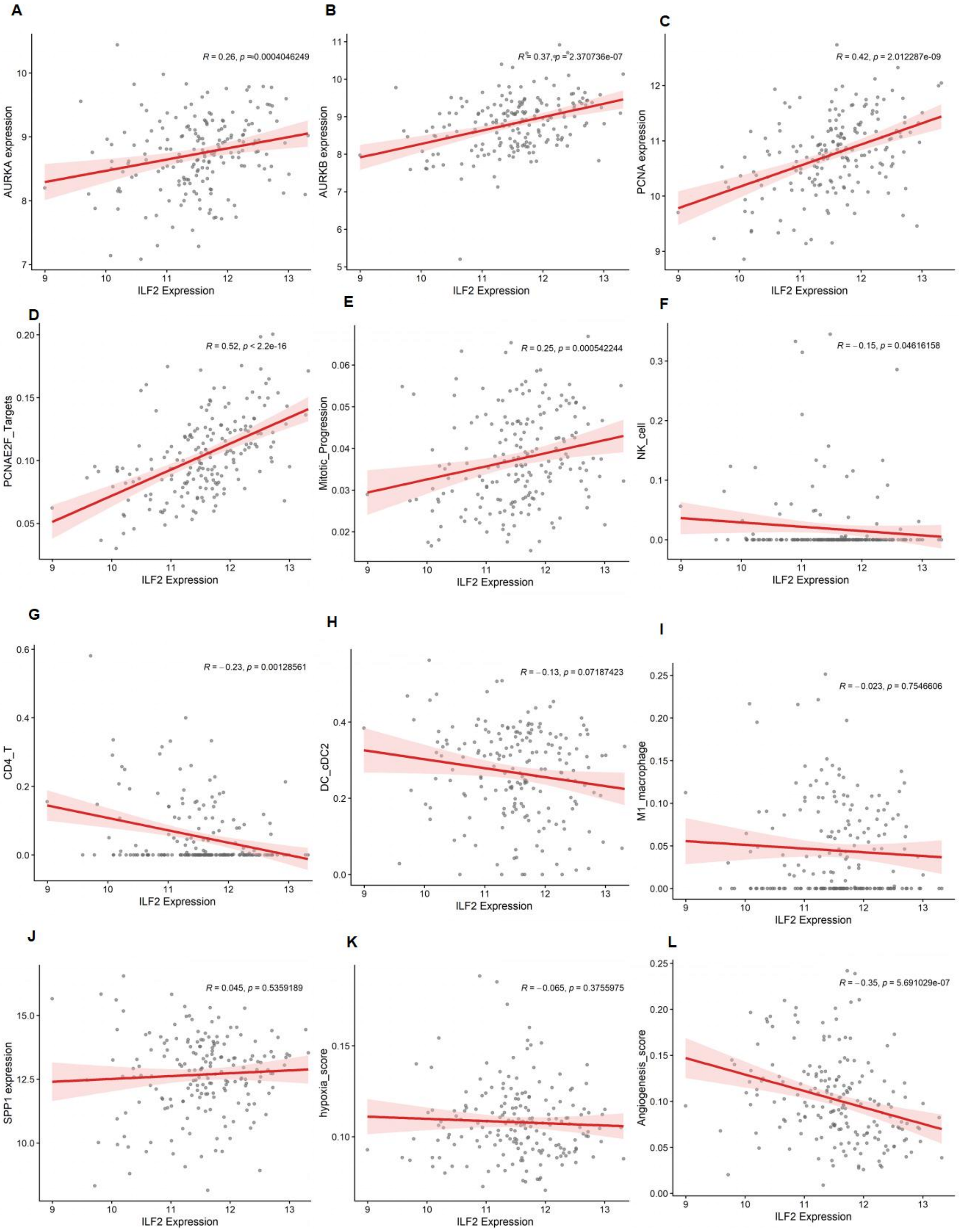



**Supplementary Figure 1. Additional correlation panels of *ILF2* with proliferation-related, immune, and stromal signatures in TNBC.**

Scatter plots showing the correlations between *ILF2* expression and (A) *AURKA*, (B) *AURKB,* (C) *PCNA*, (D) *PCNA–E2F* targets, (E) mitotic progression, (F) NK cell score, (G) $CD4^+$ T cell score, (H) DC_cDC2 score, (I) M1 macrophage score, (J)

*SPP1*, (K) hypoxia score, and (L) angiogenesis score in the GSE25066 bulk cohort ($n = 189$). Each point represents one patient. Red lines indicate linear regression fits with 95% confidence intervals. Spearman correlation coefficients (R) and P values are shown in each panel. *ILF2* was positively correlated with *AURKA* ($R = 0.26$, $P = 4.0 \times 10^{-4}$), *AURKB* ($R = 0.37$, $P = 2.37 \times 10^{-7}$), *PCNA* ($R = 0.42$, $P = 2.01 \times 10^{-9}$), *PCNA–E2F* targets ($R = 0.52$, $P < 2.2 \times 10^{-16}$), and mitotic progression ($R = 0.25$, $P = 5.4 \times 10^{-4}$). *ILF2* was negatively correlated with NK cell score ($R = -0.15$, $P = 0.046$), $CD4^{+}$ T cell score ($R = -0.23$, $P = 0.001$), and angiogenesis score ($R = -0.35$, $P = 5.69 \times 10^{-7}$). No significant correlations were observed with DC_cDC2 ($R = -0.13$, $P = 0.076$), M1 macrophage ($R = -0.023$, $P = 0.754$), *SPP1* ($R = 0.045$, $P = 0.539$), or hypoxia score ($R = -0.065$, $P = 0.376$).

Statistical significance: Correlations were assessed using Spearman's rank correlation test. $P < 0.05$ was considered statistically significant.

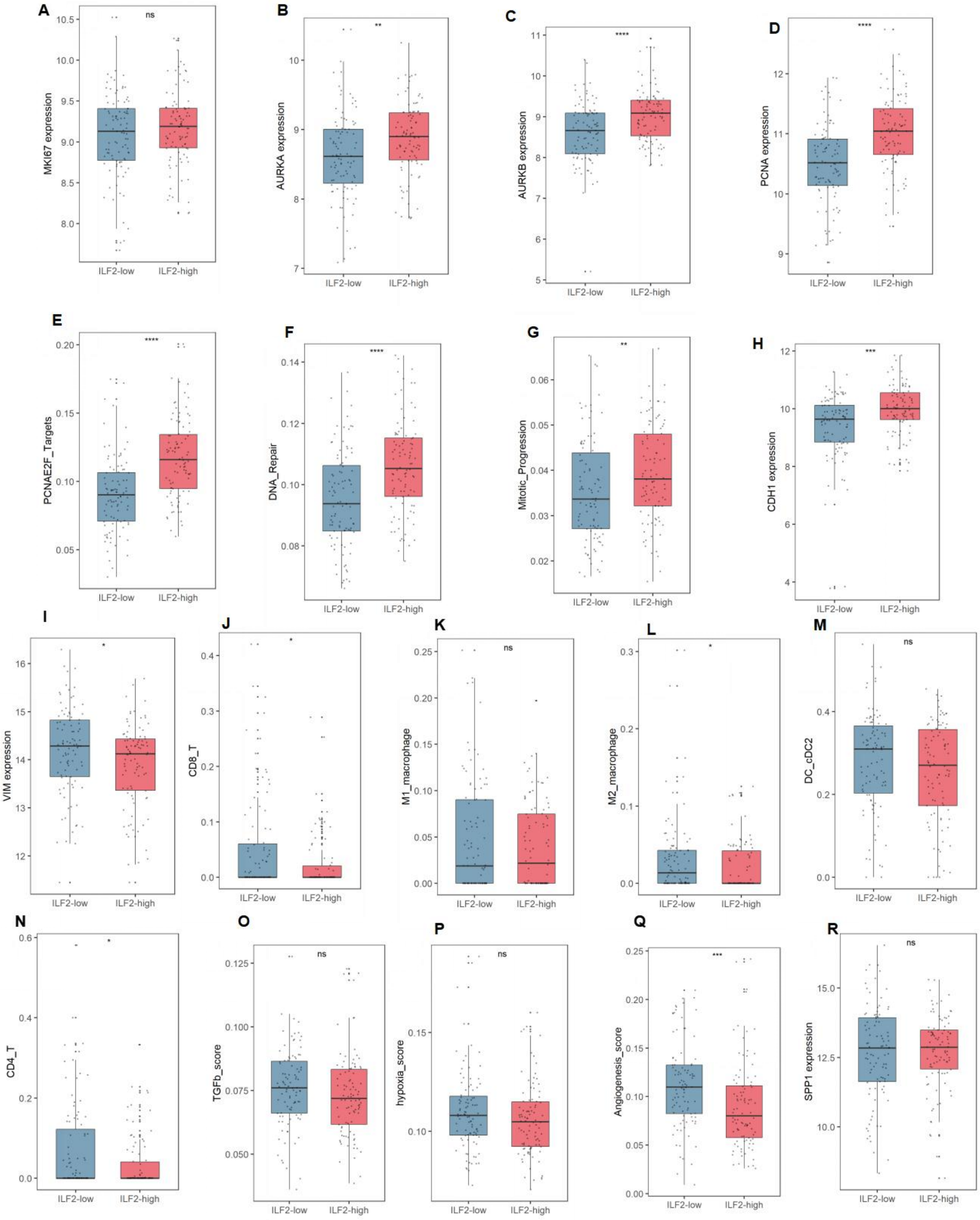


**Supplementary Figure 2. Box plots comparing proliferation-related genes, immune signatures, and stromal signatures between *ILF2*-low and *ILF2*-high tumors.**

Box plots comparing the expression of proliferation-related genes, immune signatures, and stromal signatures between *ILF2*-low (blue) and *ILF2*-high (red) tumors in the GSE25066 bulk cohort ($n = 189$). Each panel shows the median (center line), interquartile range (box), and individual data points (jitter). P values were calculated using the Wilcoxon rank-sum test. $*P < 0.05$, $**P < 0.01$, $***P < 0.001$, $****P < 0.0001$; ns, not significant.

(A) *MKI67* expression (ns).

(B) *AURKA* expression (**).

(C) *AURKB* expression (****).

(D) *PCNA* expression (****).

(E) *PCNA–E2F* targets (****).

(F) DNA repair (****).

(G) Mitotic progression (**).

(H) *CDH*1 expression (***).

(I) *VIM* expression (*).

(J) $CD8^+$ T cell score (*).

(K) M1 macrophage score (ns).

(L) M2 macrophage score (*).

(M) DC_cDC2 score (ns).

(N) $CD4^+$ T cell score (*).

(O) TGF-β score (ns).

(P) Hypoxia score (ns).

(Q) Angiogenesis score (***).

(R) *SPP1* expression (ns).

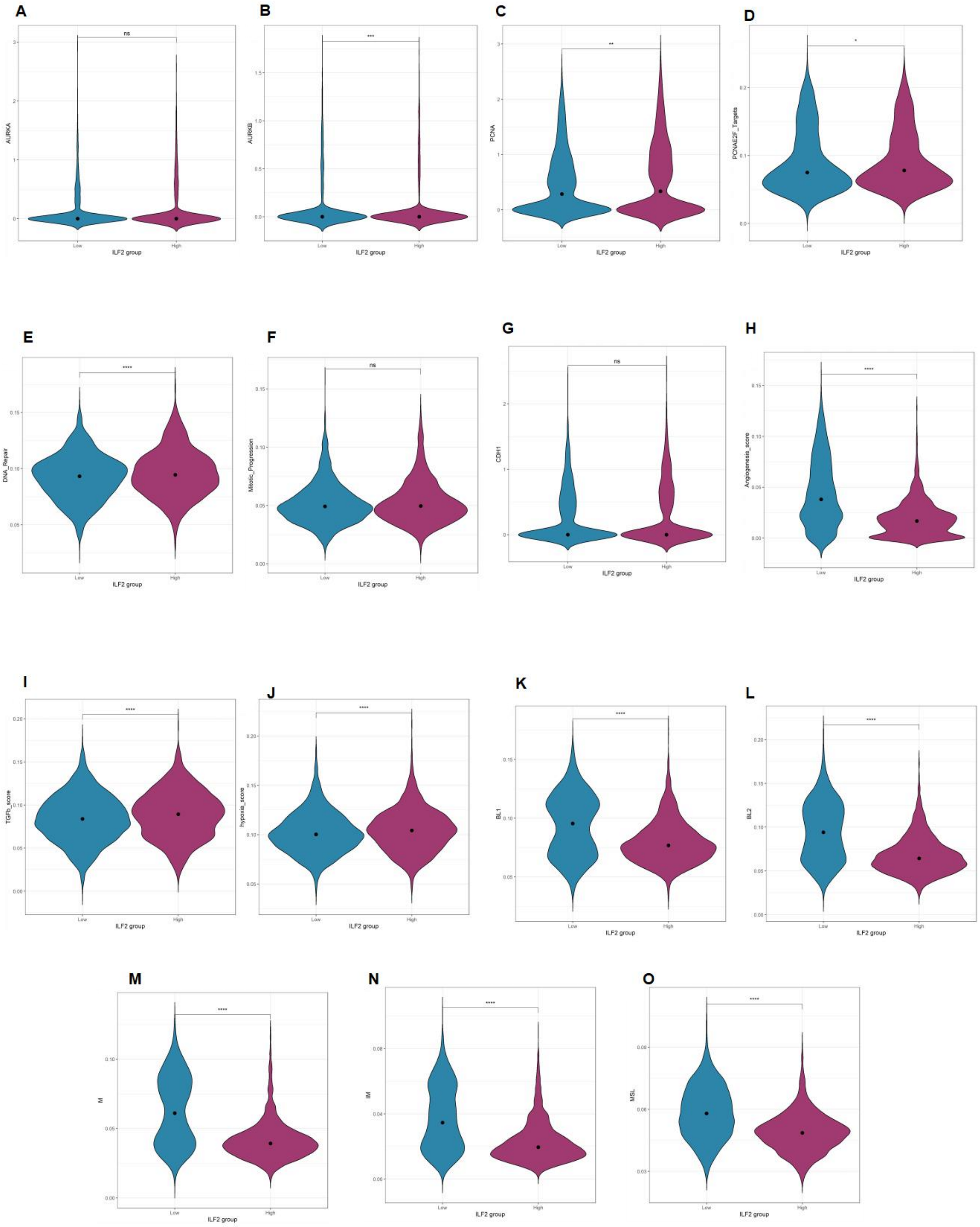



**Supplementary Figure 3. Single-cell profiling of *ILF2*-associated malignant programs in TNBC.**

Violin plots comparing the expression of indicated genes and signature scores between *ILF2*-high (red) and *ILF2*-low (blue) malignant cells. Each panel shows a violin plot with a central dot indicating the median. P values were calculated using the Wilcoxon rank-sum test. *$P < 0.05$, **$P < 0.01$, ***$P < 0.001$, ****$P < 0.0001$; ns, not significant.

(A) *AURKA* expression (ns).

(B) *AURKB* expression (***).

(C) *PCNA* expression (**).

(D) *PCNA–E2F* targets (*).

(E) DNA repair (****).

(F) Mitotic progression (ns).

(G) *CDH1* expression (ns).

(H) Angiogenesis score (****).

(I) TGF-β score (****).

(J) Hypoxia score (****).

(K) BL1 subtype score (****).

(L) BL2 subtype score (****).

(M) M subtype score (****).

(N) IM subtype score (****).

(O) MSL subtype score (****).

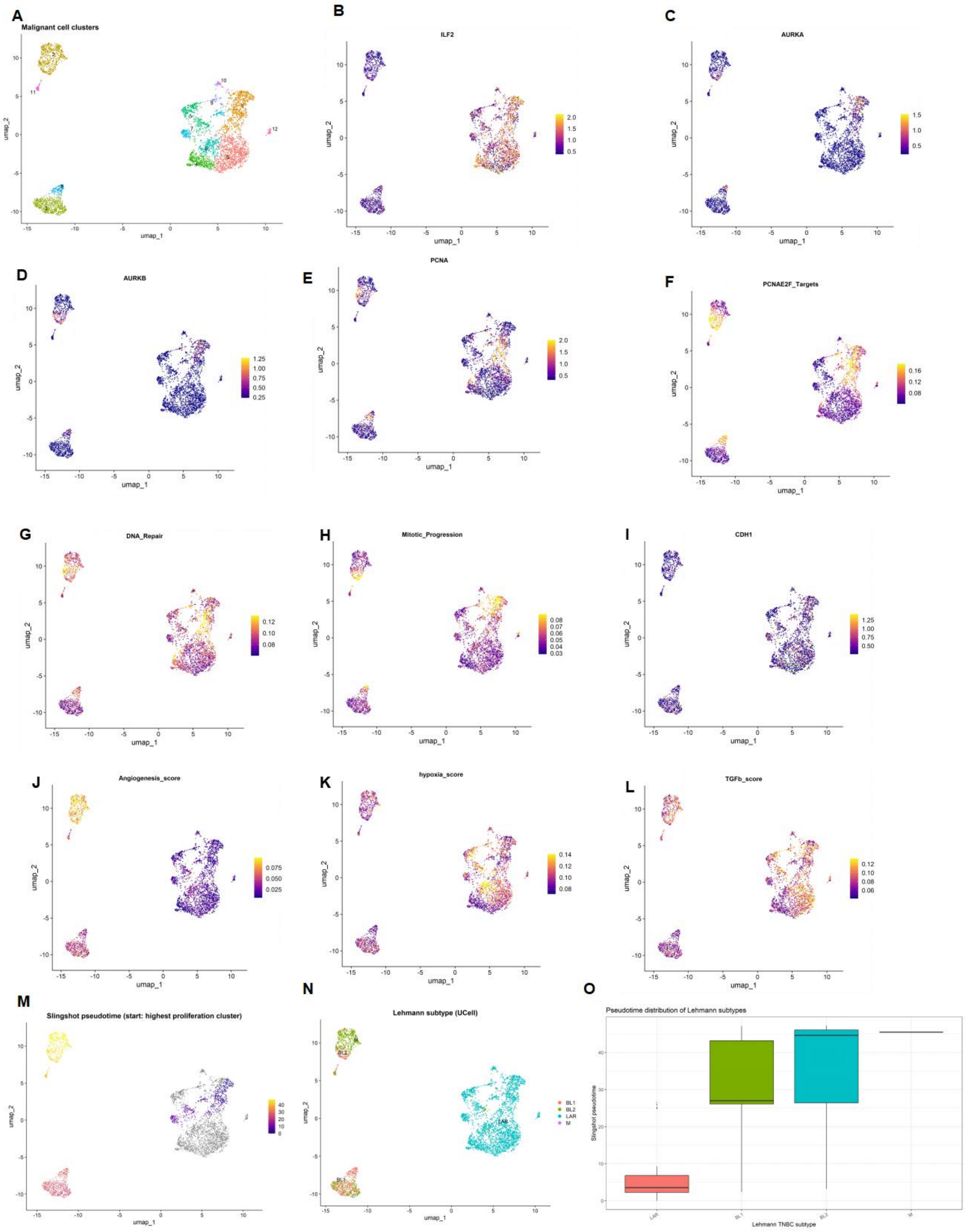


**Supplementary Figure 4. Single-cell transcriptomic profiling of malignant cells in TNBC.**

(A) UMAP projection of malignant cell clusters.

(B) UMAP projection of *ILF2* expression.

(C) UMAP projection of *AURKA* expression.

(D) UMAP projection of *AURKB* expression.

(E) UMAP projection of *PCNA* expression.

(F) UMAP projection of *PCNA–E2F* targets.

(G) UMAP projection of DNA repair signature.

(H) UMAP projection of mitotic progression signature.

(I) UMAP projection of *CDH1* expression.

(J) UMAP projection of angiogenesis score.

(K) UMAP projection of hypoxia score.

(L) UMAP projection of TGF-β score.

(M) UMAP projection of Slingshot pseudotime, with the highest-proliferation cluster as the starting point.

(N) UMAP projection of Lehmann subtype assignment based on UCell scoring.

(O) Bar plot showing the proportion distribution of Lehmann subtypes among malignant cells.

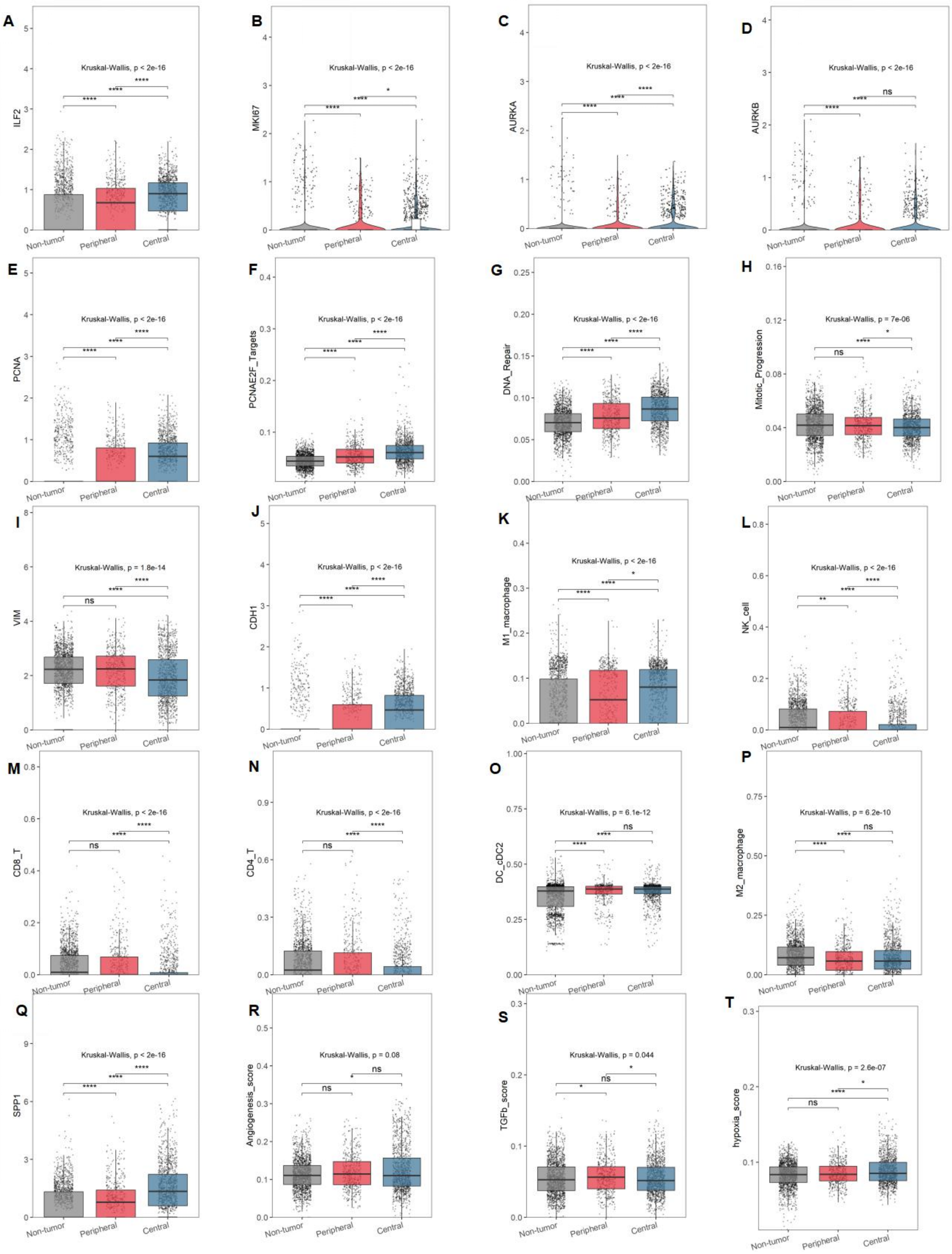



**Supplementary Figure 5. Spatial compartmentalization of *ILF2*-associated programs in TNBC tissues.**

Spatial transcriptomic profiling of TNBC tissues partitioned cancer nests into non-tumor, peripheral, and central niches. Box plots show the distribution of indicated features across the three niches. P values were calculated using the

Kruskal–Wallis test and are indicated in each panel. $*P < 0.05$, $**P < 0.01$, $***P < 0.001$, $****P < 0.0001$; ns, not significant.

(A) *ILF2* expression.

(B) *MKI67* expression.

(C) *AURKA* expression.

(D) *AURKB* expression.

(E) *PCNA* expression.

(F) *PCNA–E2F* targets.

(G) DNA repair signature.

(H) Mitotic progression signature.

(I) *VIM* expression.

(J) *CDH1* expression.

(K) M1 macrophage score.

(L) NK cell score.

(M) $CD8^+$ T cell score.

(N) $CD4^+$ T cell score.

(O) DC_cDC2 score.

(P) M2 macrophage score.

(Q) *SPP1* expression.

(R) Angiogenesis score.

(S) TGF-β score.

(T) Hypoxia score.

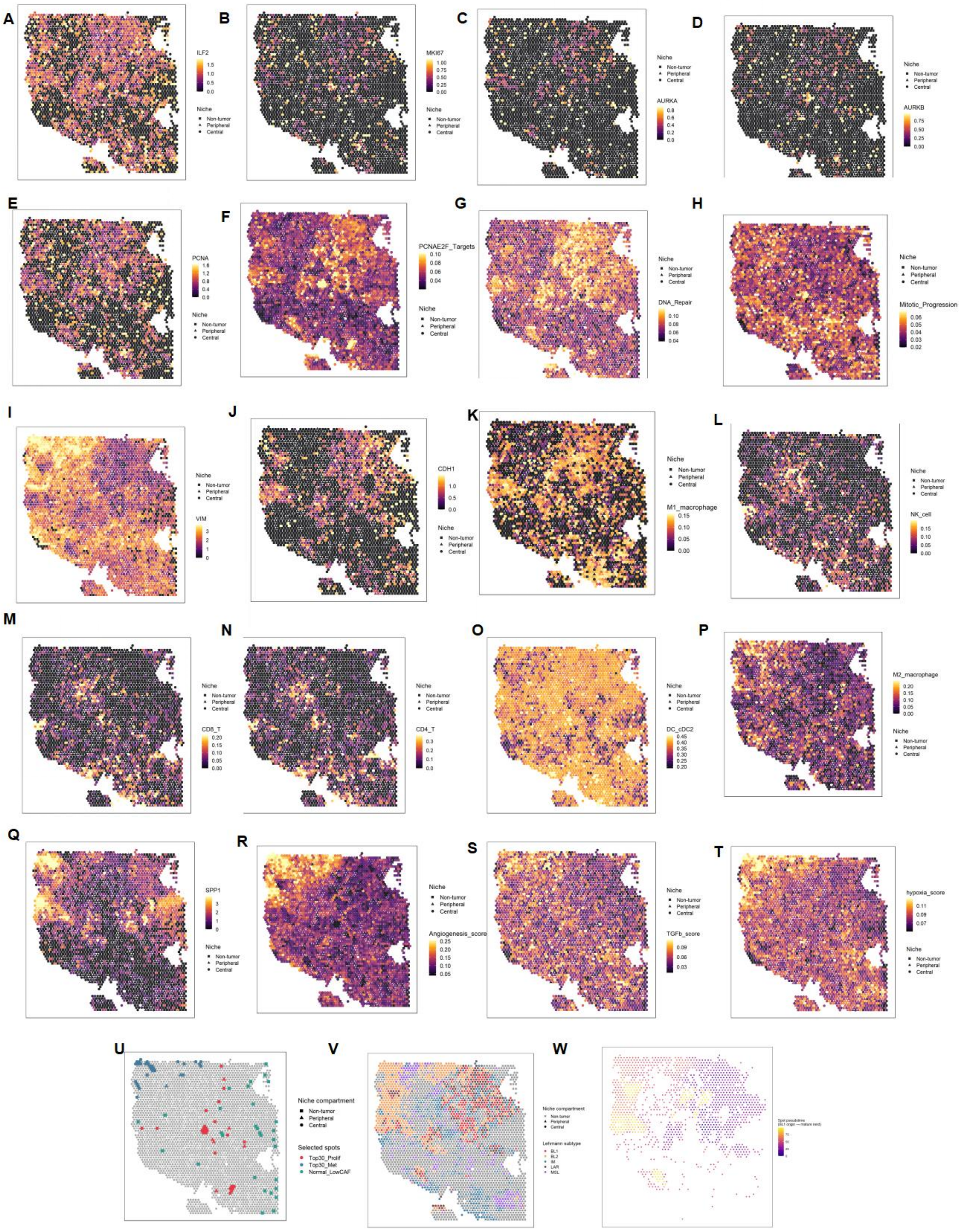


**Supplementary Figure 6. Spatial distribution of *ILF2*-associated features and niche compartments in TNBC tissues.**

Spatial transcriptomic profiling of TNBC tissues. Cancer nests were partitioned into non-tumor, peripheral, and central niches. Spatial feature plots show the distribution of indicated genes, signature scores, and niche compartments across the tissue section. Color scales represent expression levels or signature scores.

(A) *ILF2*, (B) *MKI67*, (C) *AURKA,* (D) *AURKB*, (E) *PCNA*, (F) *PCNA–E2F* targets, (G) DNA repair, (H) mitotic progression, (I) *VIM*, (J) *CDH1*, (K) M1 macrophage score, (L) NK cell score, (M) $CD8^+$ T cell score, (N) $CD4^+$ T cell score, (O) DC_cDC2 score, (P) M2 macrophage score, (Q) *SPP1,* (R) angiogenesis score, (S) TGF-β score, (T) hypoxia score. (U) Spatial distribution of niche compartments (Top30_Prolif, Top30_Met, Normal_LowCAF). (V) Spatial distribution of Lehmann subtypes assigned by UCell scoring. (W) Slingshot pseudotime trajectory showing niche distribution, with the BL1 cluster as the starting point.

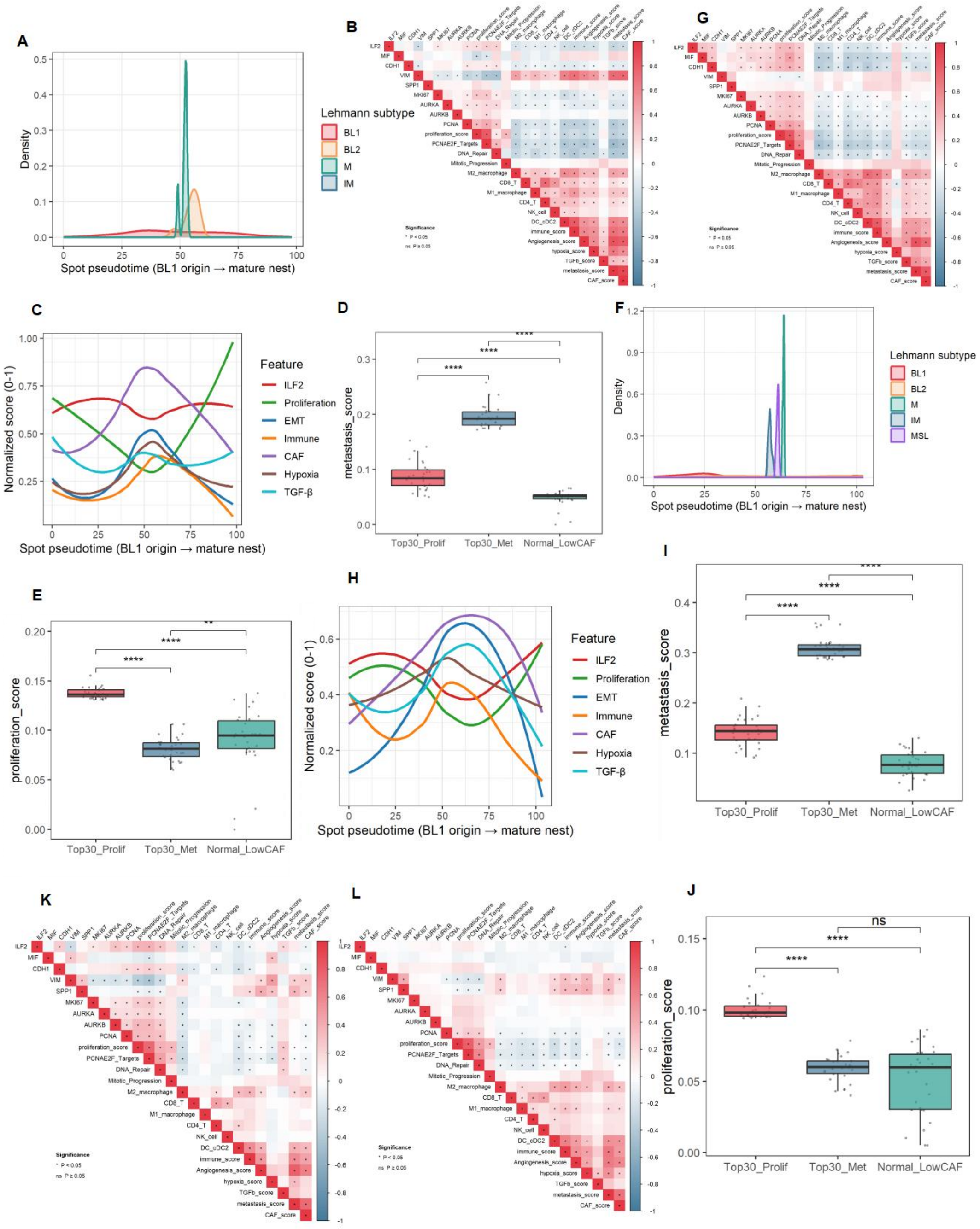


**Supplementary Figure 7. External validation of the cancer nest maturation model in independent TNBC Visium samples (GSE210616).**

(A–E) Validation in sample GSM6433595: (A) distribution of Lehmann subtypes along spatial pseudotime; (B) Spatial distance heatmap showing the spatial proximity between *ILF2* and key signatures; (C) dynamic changes of *ILF2*, proliferation, EMT, immune, CAF, hypoxia, and TGF-β signatures along spatial pseudotime; (D) metastasis score across Top30 proliferative, Top30 metastatic, and Normal low-CAF spots; (E) proliferation score across the same three groups.

(F–J) Validation in sample GSM6433611, with the same panel types as A–E.

(K–L) Spatial distance heatmaps of *ILF2* and *MIF* in additional independent samples GSM6433625 (K) and GSM6433607 (L), showing sample-dependent spatial proximity patterns of *MIF*.

Across the two fully validated samples, *ILF2* was positively correlated with proliferation and negatively correlated with immune and CAF signatures. The U-shaped dynamics of *ILF2*/proliferation and inverse U-shaped dynamics of CAF/immune signatures were consistently reproduced.

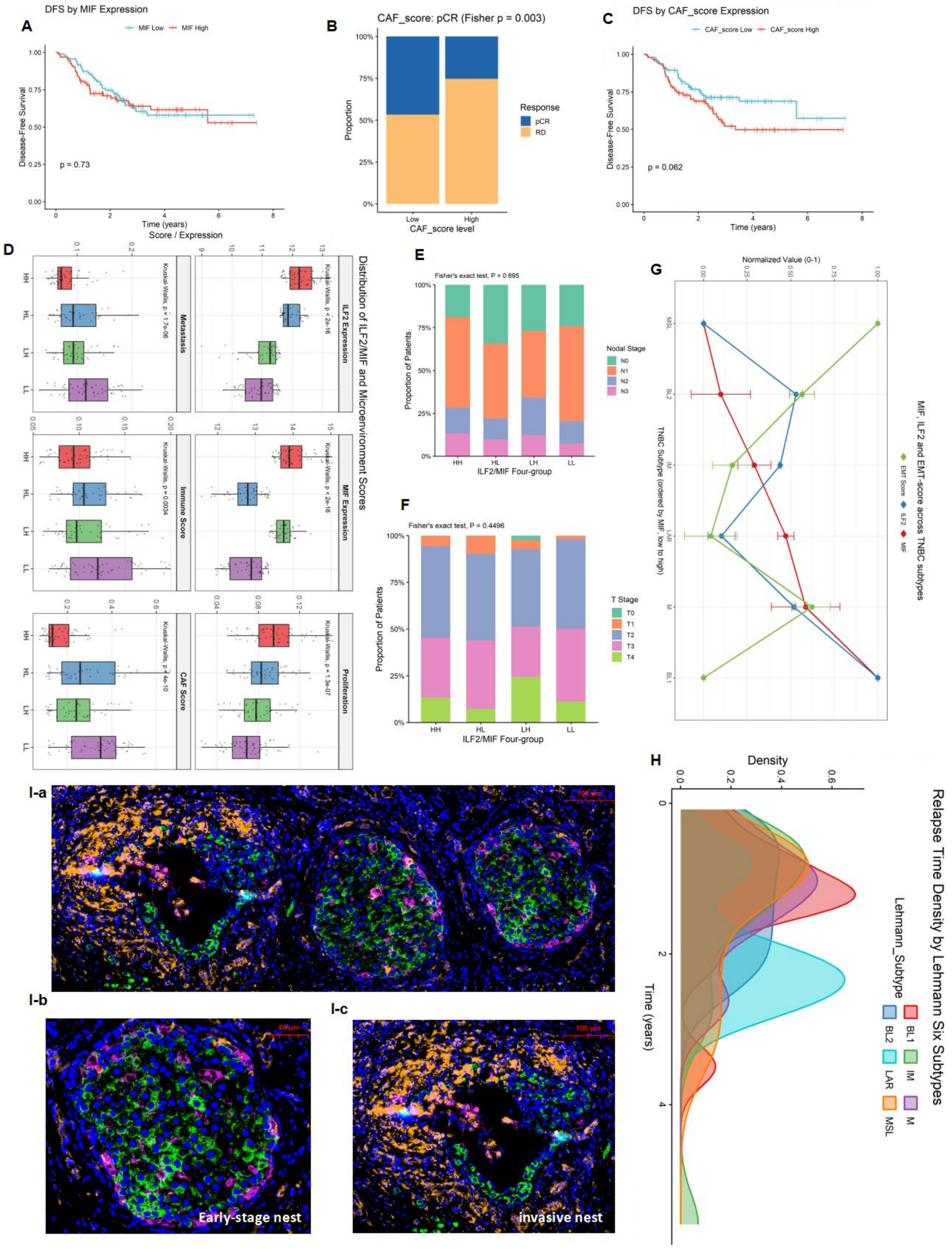



**Supplementary Figure 8. Limitations of single-marker evaluation and microenvironmental characteristics across the *ILF2/MIF* four groups and Lehmann subtypes.**

(A) Kaplan–Meier curves of DFS stratified by *MIF* expression alone. *MIF* alone failed to stratify patient outcomes (log-rank $P = 0.73$).

(B) Stacked bar plot showing pCR rates stratified by CAF signature score (high vs. low; Fisher's exact test, $P = 0.003$).

(C) Kaplan–Meier curve of DFS stratified by CAF signature score, showing no significant stratification (log-rank $P = 0.062$).

(D) Microenvironmental landscape across the four *ILF2*/*MIF* groups. Box plots showing the distribution of *ILF2*, *MIF*, proliferation score, metastasis score, immune score, and CAF score across the four groups (HH, HL, LH, LL). The groups exhibit distinct ecological signatures:

The HH group (*ILF2*-high/*MIF*-high) displays the highest proliferation and the lowest CAF and immune scores, consistent with an early-stage, matrix-poor, and immune-desert niche driven by active tumor proliferation.

The LL group (*ILF2*-low/*MIF*-low) shows the highest metastasis score and the highest immune score, indicating that without the MIF-mediated immune shield, the relatively indolent tumor cells allow significant immune infiltration.

The LH group (*ILF2*-low/*MIF*-high) exhibits an intermediate immune score, higher than the HH group but lower than the LL group, suggesting that the high MIF expression in this group counteracts the immune infiltration typically associated with low *ILF2* levels.

The HL group (*ILF2*-high/*MIF*-low) exhibits an intermediate profile.

P values were calculated using the Kruskal–Wallis test.

(E) Association between the *ILF2/MIF* four-group classification and nodal status. Stacked bar plot showing the distribution of nodal stages (N0–N3) across the four groups. No significant association was observed (Fisher's exact test, $P = 0.695$), indicating that the *ILF2/MIF* classifier reflects intratumoral biological behavior independently of anatomical nodal burden.

(F) Association between the *ILF2/MIF* four-group classification and tumor size (T stage). Stacked bar plot showing the distribution of T stages (T0–T4) across the four groups. No significant association was observed (Fisher's exact test, $P = 0.4496$), confirming that the classifier captures biological risk beyond anatomical tumor size.

(G) Line plot showing the trends of *MIF*, *ILF2*, and EMT signature scores across TNBC subtypes ranked by *MIF* expression level.

(H) Density plot showing the relapse time distribution across the Lehmann six subtypes. BL1 exhibited an early-peaking recurrence risk, whereas LAR and MSL displayed a delayed and broadened recurrence timeline.

(I) Multiplex immunofluorescence (mIF) reveals distinct spatial patterns of MIF across cancer nest maturation stages. (I-a) Panoramic view showing the heterogeneity of the tumor microenvironment, with adjacent nests at different maturation stages. (I-b) High-magnification view of an early-stage cancer nest (50 μm scale). Note the intact PanCK+ (green) tumor core with sparse Vimentin+ (orange) CAFs. At this stage, MIF (magenta) is present both within and around the tumor core, consistent with a tumor-derived autocrine pattern. (I-c) High-magnification view of an invasive cancer nest (100 μm scale). Note the massive accumulation of Vimentin+ CAFs (orange) and robust MIF (magenta) release in the invasive margin, where they highly co-localize to initiate the formation of a dense stromal barrier. DAPI (blue) marks nuclei.

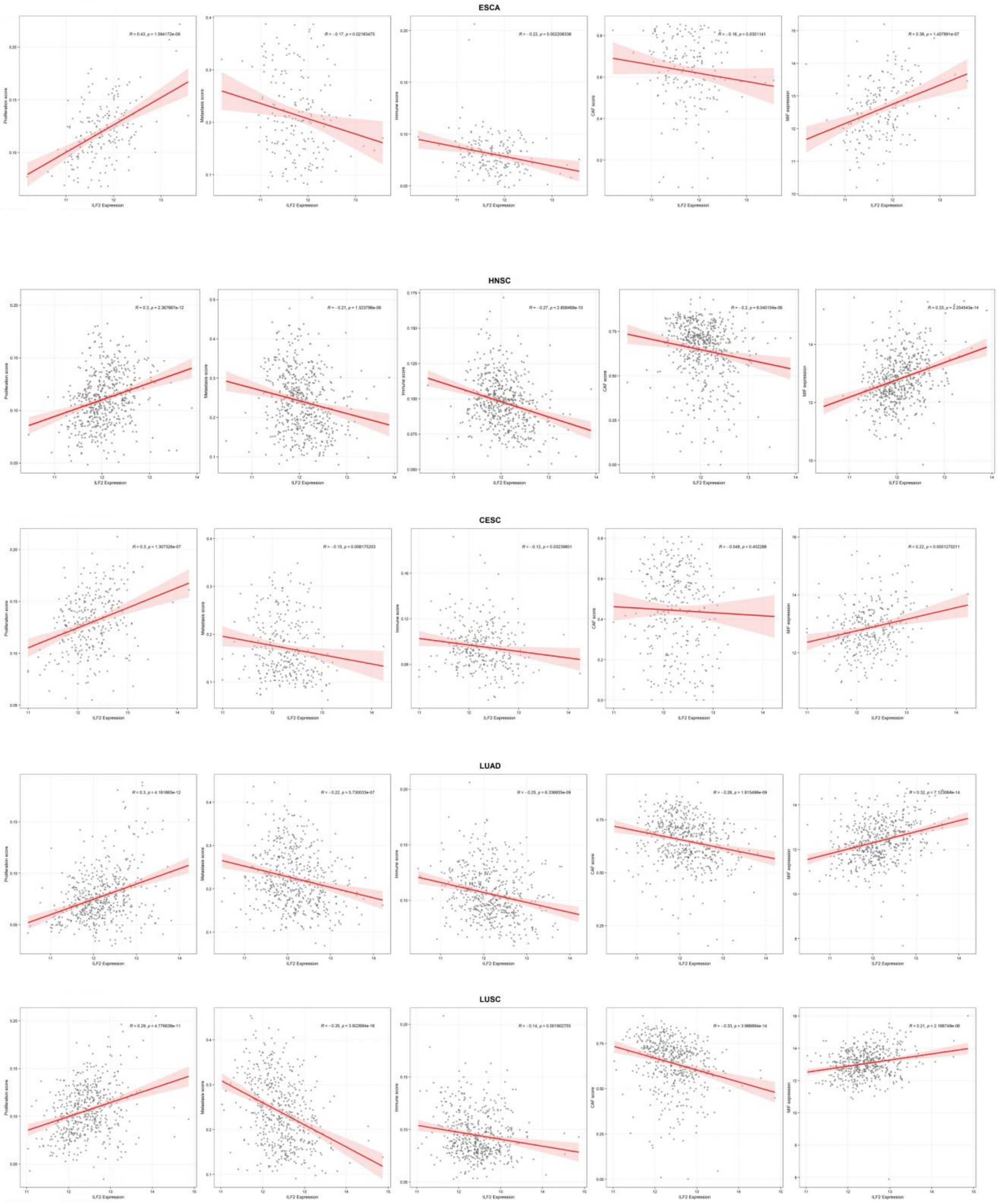



**Supplementary Figure 9. Pan-cancer correlation analysis of *ILF2* with proliferation, metastasis, immune, CAF, and *MIF* signatures across five TCGA cancer types.**

Scatter plots showing the correlations between *ILF2* expression (x-axis) and five features (y-axis) across five TCGA cancer types: CESC, ESCA, HNSC, LUAD, and

LUSC. Rows correspond to cancer types; columns correspond to proliferation score, metastasis score, immune score, CAF score, and *MIF* expression, respectively. Each point represents one tumor sample. Red lines indicate linear regression fits with 95% confidence intervals. Spearman correlation coefficients (R) and P values are shown in each panel. Sample sizes: CESC ($n = 303$), ESCA ($n = 184$), HNSC ($n = 520$), LUAD ($n = 515$), LUSC ($n = 502$). Across all five cancer types, *ILF2* showed consistent correlations with proliferation, metastasis, immune, CAF, and *MIF* signatures, supporting the pan-cancer conservation of the *ILF2*-associated program.
